# Atomistic and experimental insights reveal phospholipid-targeted membrane remodelling as a unifying mechanism of ZnO nanocluster-induced cross-kingdom cellular dysfunction

**DOI:** 10.64898/2026.12.03.770085

**Authors:** Eilita Chatterjee, Sarvesh K. Mishra, Aryan Kumar, Subhashree P. Panda, Satyabrata Bhattacharya, Pratyasha Rudra, Tumpa Mahato, Jayanta Mandal, Swastik Mondal, Sandip Mukherjee, Sangram Sinha, Santanu Paul

## Abstract

The prevailing mechanistic approach of reactive oxygen species (ROS) or zinc-ion dissolution-centric bioactivity of zinc oxide (ZnO) nanomaterials is described as a downstream consequence rather than the initiating molecular contact. The molecular basis of the initial recognition of biological membranes by metal oxides, including ZnO nanomaterials, remains poorly understood, hindering the rational design of nano-bio membrane interactions. Here, we characterize membrane targeting by biogenic ZnO nanoclusters (B-ZnONCs) at the atomistic level and their relationship to downstream cytotoxicity across bacteria and cancer cells. Classical molecular dynamics simulations revealed the onset of persistent adsorption of B-ZnONCs onto an anionic *Staphylococcus aureus*-like membrane, despite the net negative charge of both, with close membrane association emerging at 16.2 ns, and coordinatively unsaturated surface Zn sites forming close, multi-oxygen contacts with lipid phosphate groups consistent with a six-coordinate arrangement. We then evaluated a representative bound geometry using our quantum-mechanics-informed MACE-LoRA interatomic potential. The favourable single-point interaction energy obtained (ΔE_int = −112.6 kJ mol⁻¹) is consistent with Zn-phosphate coordination as a plausible contributor to membrane adsorption. Independent of this computational finding, membrane permeabilization and structural damage following B-ZnONCs exposure were confirmed experimentally in bacteria. Interestingly, the findings raised the possibility that the same mechanism of nano-bio interaction may extend across kingdoms as well. In A549 lung carcinoma cells, B-ZnONCs induce membrane disruption, which is accompanied by pronounced F-actin disintegration, impaired migration, 3D spheroid growth, mitochondrial dysfunction, intrinsic apoptosis, and bioenergetic collapse, thereby suppressing ATP generation and eliminating metabolic compensation. Altogether, these atomistic and experimental findings position membrane phospholipid targeting as a unifying early event in the cross-kingdom bioactivity of B-ZnONCs and identify interfacial Zn-phosphate coordination as a candidate molecular basis for this targeting.

## Introduction

Zinc oxide (ZnO) nanomaterials have emerged as one of the most extensively investigated metal oxide nanoplatforms in nanomedicine because they combine intrinsic biocompatibility, semiconducting properties, scalable synthesis, and versatile biological functionality within a single material system [1,2]. Unlike conventional bactericidal or chemotherapeutic agents, which typically target specific biomolecular pathways, ZnO nanoclusters (ZnONCs) exhibit broad-spectrum activity against pathogenic bacteria and numerous human cancer cells concurrently [3,4]. Premanathan et al. (2011) [5] demonstrated this dual activity, showing preferential killing of HL60 leukaemia cells and enhanced antibacterial activity against the Gram-positive bacterium Staphylococcus aureus. The susceptibility of bacterial membranes has been associated, in part, with their anionic and phosphate-rich character, which can promote nanoparticle association [6], while cancer cell membranes exhibit increased negative surface charge and modified phospholipid composition [7]. Direct membrane interaction studies have shown ZnONCs preferentially associate with phospholipids enriched in cancer membranes, including phosphatidylcholine, phosphatidylethanolamine, cholesterol, phosphatidylglycerol, and palmitoyl-oleoyl-phosphatidylglycerol (POPG) [8], while model membrane studies have demonstrated specific interaction with phosphatidylinositol and phosphatidylcholine headgroups [9].

Despite the rapid expansion of experimental studies, the molecular basis of ZnO bioactivity remains ambiguous. Multiple mechanisms have been proposed, including ROS generation, Zn²⁺ dissolution, electrostatic adsorption, membrane disruption, and apoptosis [5,10]. Although each is supported by evidence, most are observed after nanoparticle-cell contact and trigger downstream consequences rather than the initiating molecular event. A nanoparticle’s biological identity at first contact, shaped by a defined ligand shell or protein corona, is now understood to be a primary determinant of its biological trajectory [11]. Therefore, identifying the primary physicochemical interaction at the nano-bio interface remains a central mechanistic challenge. The mechanistic challenge is further amplified for ZnONCs, whose physicochemical properties differ from those of chemically synthesised counterparts.

Green-synthesized nanoparticles contain distinctive phytochemicals that govern nucleation and surface stabilisation, thereby yielding nanostructures enriched with surface defects and coordinatively unsaturated zinc sites [12,13]. Biogenic nanostructures display enhanced bioactivity despite comparable crystal structures, suggesting that surface chemistry governs biological performance [12], a pattern corroborated by nanostructures of identical composition that exhibit different bioactivity depending on defect-mediated ROS generation [14]. Yet, the molecular origin of this surface-chemistry-dependent bioactivity remains unresolved. However, from the coordination chemistry perspective, a compelling mechanistic hypothesis emerges. Biological membranes are enriched with phospholipids whose phosphate headgroups present electron-rich oxygen atoms as Lewis bases, whereas coordinatively unsaturated Zn atoms on ZnONCs represent Lewis acidic centres. Experimental studies have demonstrated that Zn²⁺ can form complexes with phospholipid phosphate groups, altering their conformation, hydration, and membrane phase behaviour, with the zinc–phosphate interaction involving a substantial contribution beyond purely electrostatic attraction [15]. Such Zn-O coordination underpins zinc-containing enzymes and metalloproteins [16]. However, these findings do not establish whether Zn centres on the ZnO nanocluster surface can engage membrane phosphate oxygens through analogous coordination interactions.

Despite the central role of zinc coordination chemistry, this principle has rarely been considered for ZnO-membrane interactions. Studies have shown that protein corona formation enhances ZnO membrane activity [17], and that the interfacial potential at the ZnO-bacteria interface determines antimicrobial activity [6]. These observations underscore membrane contact as an important early event in ZnO–biological interactions. However, the atomic-level nature of this contact, whether Lewis acid-base coordination between surface Zn centres and phosphate oxygens constitutes the initiating molecular event, remains to be determined. Addressing this question requires an atomistic description with quantum-level fidelity. Conventional MD simulations rely on fixed-topology force fields incapable of describing dynamic coordination chemistry, whereas quantum approaches [18] are computationally intractable for membrane-scale systems. Machine-learned interatomic potentials, particularly MACE and its LoRA strategy [19,20], overcoming this limitation by combining quantum accuracy with classical efficiency.

The biological relevance of identifying such an interfacial mechanism can be further examined across distinct biological membrane environments. This transferability is plausible because both bacterial and cancer membranes are enriched in anionic phospholipids. S. aureus membranes are dominated by POPG and cardiolipin [21,22], while A549 lung cancer cells exhibit phospholipid profiles influencing membrane fluidity [23]. This shared membrane chemistry provides a rationale for testing whether a common Zn–phosphate coordination mechanism operates across bacterial and mammalian targets. Membrane remodelling initiates a hierarchical cascade altering cytoskeletal organization and propagating to mitochondrial dysfunction, bioenergetic collapse, and apoptosis [24–28]. Evidently, biophysical membrane stress and ROS generation affect the core apoptotic machinery, where membrane perturbations potentially dictate cellular metabolism [29,30]. While the link between membrane damage and repair is well established, the plasma membrane stress and the associated cytoskeletal and bioenergetic dysfunction remain poorly defined, particularly in the context of membrane-active drugs. How acute membrane disruption by ZnONCs translates into cytoskeletal disintegration, cell-cycle arrest, impaired ATP production, and intrinsic apoptosis remains to be elucidated. The present study describes the biogenic synthesis and comprehensive characterization of ZnONCs using *C. thevetia* flower (petal) extract. LC-MS/MS-based analyses have demonstrated substantial diversity in plant metabolites and marked differences in their relative abundance among different organs, with flowers containing diverse classes of flavonoids, polyphenols, organic acids, and steroids [31]. Such phytochemical diversity may influence plant-mediated nanoparticle formation and surface chemistry. We therefore hypothesized that phytochemicals present in the petals used for ZnONC synthesis could participate in nanoparticle formation and surface stabilization, thereby influencing their biological activity. Although ZnONCs have been synthesized using various plant extracts, *C. thevetia* petal extract-mediated synthesis has not been reported previously. Furthermore, MD simulations integrated with the MACE-LoRA machine-learning interatomic potential were employed to determine whether Lewis acid-base coordination underlies nanoparticle-membrane recognition, with studies of bacterial and human carcinoma cells used to examine the resulting biological dysfunctions.

## 2. Materials and Methods

### 2.1. Materials, preparation and phytochemical analysis of petal extract

Fresh flowers of *Cascabela thevetia* (L.) Lippold (Orange Oleander) was collected from Haripal, Hooghly, West Bengal, India. The plant was taxonomically authenticated, and a voucher specimen (Accession No. 20645) was deposited in the Herbarium, Department of Botany, University of Calcutta, Kolkata, India. All chemicals and bacterial culture media used in this study were of analytical grade and purchased from HiMedia Laboratories Pvt. Ltd. (Mumbai, India).

For the preparation of the aqueous petal extract, fresh orange petals (10 g) were thoroughly washed with running tap water, then with distilled water, to remove surface impurities. The petals were finely chopped and extracted in 100 mL of distilled water at 60 °C for 30 min under continuous stirring. The extract was sequentially filtered through a fine sieve and Whatman No. 1 filter paper, then centrifuged at 5000 rpm for 5 min to remove residual particulate matter. The resulting clear supernatant was collected, adjusted to the required volume, and stored in an amber bottle at 4 °C until further use. The phytochemical composition of the aqueous extract was evaluated by qualitative screening for major classes of secondary metabolites, including alkaloids, flavonoids, phenolics, tannins, saponins, terpenoids, glycosides, steroids, and reducing sugars. Functional groups associated with these phytoconstituents were identified by Fourier transform infrared (FTIR) spectroscopy using either the KBr pellet or ATR mode over the spectral range of 4000–400 cm⁻¹ with a spectral resolution of 4 cm⁻¹.

### 2.2. Synthesis and Characterization of ZnO Nanoclusters (ZnONCs)

ZnONCs were synthesised by the green precipitation method using aqueous petal extract of *C. thevetia* (L.) Lippold. 30 mL of the extract was added to 100 mL of 0.1 M zinc sulphate (ZnSO₄) solution under continuous stirring for 2 h at room temperature. The pH was adjusted to 9 by slowly adding 20 mL of 1 M NaOH, and the mixture was incubated overnight. The reaction mixture was irradiated in a 900 W convection microwave oven (Godrej GME 725 CF2 PZ, Godrej Enterprises, India) for 5 min to convert Zn (OH)_2_ into ZnO nanoparticles. The obtained precipitate was washed three to four times with ethanol and distilled water, dried in hot-air oven and collected as ZnONC powder.

The synthesised ZnONCs were characterised by UV-Vis spectroscopy, X-ray diffraction (XRD), Fourier-transform infrared (FTIR) spectroscopy, field-emission scanning electron microscopy (FE-SEM), transmission electron microscopy (TEM), energy-dispersive X-ray spectroscopy (EDX), dynamic light scattering (DLS) and zeta (ζ)-potential analysis. The crystallite size was calculated by using the Scherrer equation D = Kλ/βcosθ, where K = 0.94.

### 2.3. Antibacterial Activity and Membrane Damage Induced by B-ZnONCs

The antibacterial activity of B-ZnONCs was evaluated against *Staphylococcus aureus* (MTCC 96) and *Escherichia coli* (MTCC 77) using broth dilution and agar well diffusion assays. MIC and MBC were determined by incubating bacterial suspensions (∼1.5 × 10⁸ CFU mL⁻¹) with different concentrations of B-ZnONCs in Mueller–Hinton broth at 37 °C for 24 h. For agar well diffusion, Mueller–Hinton agar plates inoculated with bacterial lawns were loaded with 100 μl of nanoparticle suspensions at concentrations of 100, 200, and 400 μg/mL or ppm, respectively. Ampicillin (100 μg/mL) and sterile distilled water served as positive and negative controls, respectively. After incubation at 37 °C for 24 h, inhibition zone diameters were recorded. All experiments were performed in triplicate.

To investigate the antibacterial mechanism, *S. aureus* and *E. coli* cells (∼1 × 10⁸ CFU/ml) were treated with B-ZnONCs (400 ppm or 400 μg/mL) for 4 h at 37 °C. Surface morphological changes were examined by field-emission scanning electron microscopy (FE-SEM). Membrane integrity was further assessed by dual DAPI-PI staining. After treatment, bacterial cells were stained with DAPI (1 μg/ml) and PI (5 μg/ml) for 15 minutes in the dark and visualized by fluorescence microscopy [32]. DAPI stained all bacterial cells, whereas PI selectively penetrated membrane-compromised cells, enabling the assessment of nanoparticle-induced membrane damage.

### 2.4. Mammalian cell culture

Human lung adenocarcinoma (A549) cells and HCT-116 colon cancer cells were procured from the National Centre for Cell Science (NCCS), Pune, India, and BEAS-2B human bronchial epithelium was purchased from ATCC, USA. The cells were cultured in Dulbecco’s Modified Eagle Medium (DMEM) supplemented with foetal bovine serum (FBS), sodium bicarbonate, sodium pyruvate, balanced salt solution (BSS), L-glutamine, glucose, and non-essential amino acids to provide optimal nutritional support for cell growth. The culture medium was further supplemented with penicillin (100 IU/ml) and streptomycin (100 µg/ml) to prevent bacterial contamination. Cells were maintained at 37 °C in a humidified incubator with 5% CO₂ under standard cell culture conditions and sub-cultured regularly to ensure exponential growth and viability.

### 2.5. Cytotoxicity evaluation of B-ZnONCs on A549 cells

The cytotoxic activity of B-ZnONCs was assessed using the MTT assay by established protocol [32] to determine the IC₅₀. Briefly, after the treatment period, 50 µl of 0.5mg/ml MTT solution (Sigma-58945) was added to each well and incubated for 3 h at 37°C with 5 % CO₂. Thereafter, the formazan crystals were dissolved by adding 150 µL/well of DMSO (Himedia-TC185), incubated for 1.5 h at 37°C, and the absorbance was measured at 570 nm using a microplate reader (BioTek Cytation 5 imaging reader).

### 2.6. Cell migration and colony formation assay

Cell migration was evaluated using a wound-healing scratch assay. Briefly, A549 cells (2×10^5^) were seeded in 6-well plates and allowed to grow to approximately 90–100% confluence. A uniform linear scratch was created across the cell monolayer using a sterile pipette tip. The detached cells were gently removed by washing the wells twice with phosphate-buffered saline (PBS). Fresh medium containing B-ZnONCs at the 15 and 25 ppm concentrations was then added, and the cells were incubated for 24 and 48 h. Compared with the control plate, images were captured at 0 hr (immediately after the treatment) and at 24 and 48 h by (microscope name). A colony formation (clonogenic) assay was performed to evaluate the long-term proliferative capacity of A549 cells following treatment with B-ZnONCs. Briefly, A549 cells (1×10³ cells/35 mm culture plate) were allowed to attach for 24 h and then treated with B-ZnONCs at 15 ppm and 25 ppm for 24, 48, and 72 h. After treatment, the cells were washed with phosphate-buffered saline (PBS), replenished with fresh complete medium, and incubated for an additional 10 days to allow colony formation. The resulting colonies were stained with crystal violet, imaged, and analysed for colony number, size, and morphology to determine the effect of B-ZnONCs on A549 cell clonogenic survival.

### 2.7. Three-Dimensional (3D) Spheroid Formation Assay

The effect of B-ZnONCs on spheroid formation was evaluated using a published protocol. Briefly, A549 cells were seeded in a 24-well ultra-low attachment plate with spheroid media [32]. The lung-spheroids were then treated with B-ZnONCs at 15 and 25 ppm, with untreated spheroids serving as the control. The spheroid-forming ability was assessed after 15 days of incubation. 3 distinct experiments were conducted to count lung-spheroids with an exclusion size >50µm.

### 2.8. Assessment of cell membrane perturbation by FE-SEM and PI

FE-SEM was used to evaluate morphological alterations and plasma membrane damage induced by B-ZnONCs in A549 cells. Briefly, A549 cells were seeded onto sterile glass coverslips, allowed to adhere overnight, and treated with 25 ppm B-ZnONCs for 24 h; untreated A549 cells served as the control. Following treatment, cells were washed with phosphate-buffered saline (PBS), fixed with 2% paraformaldehyde, dehydrated through a graded ethanol series (30–100%), air-dried overnight, mounted on carbon adhesive tape, and examined using FE-SEM to assess changes in cell morphology and membrane integrity. Subsequently, PI is a fluorescent dye used to assay membrane integrity because it is membrane-impermeant. Experiments were conducted according to the standardised protocol. Briefly, A549 cells were seeded onto sterile glass coverslips, allowed to adhere overnight, and treated with or without 25 ppm B-ZnONCs for 24 h. Then, A549 cells were washed twice with sterile PBS, and PI (1 µg/mL) was added. The cells were incubated for 30 minutes at room temperature and mounted on a glass slide for fluorescence microscopy (Leica IX83).

### 2.9. Deciphering ROS, MMP and cell cycle analysis by flow cytometry

Intracellular reactive oxygen species (ROS) were measured using the fluorogenic probe 2′,7′-dichlorodihydrofluorescein diacetate (DCFH-DA). Briefly, A549 cells were cultured to approximately 70% confluence and treated with B-ZnONCs at 15 and 25 ppm for 24 and 48 h. Following treatment, cells were harvested, washed with phosphate-buffered saline (PBS), and incubated with 10 µM DCFH-DA at 37°C for 30 min in the dark. After washing, intracellular ROS levels were quantified by flow cytometry (525 nm emission), and fluorescence intensity, proportional to ROS production, was measured using Cytoflex (Perkin Elmer) flow cytometry. Mitochondrial membrane potential (MMP) was assessed using the fluorescent probe rhodamine 123. Briefly, A549 cells were cultured to approximately 70% confluence and treated with B-ZnONCs for 24 and 48 h. Following treatment, cells were harvested, washed with phosphate-buffered saline (PBS), and incubated with 5 µg/ml rhodamine 123 at 37°C for 1 h in the dark. After washing, the cells were resuspended in PBS, and MMP was analysed by flow cytometry (525 nm emission). Changes in rhodamine 123 fluorescence, indicative of mitochondrial membrane depolarization, were measured by flow cytometry. Cell cycle analysis was performed to evaluate the effect of B-ZnONCs on cell cycle progression in A549 cells by measuring cellular DNA content using PI staining. A549 cells were treated with B-ZnONCs (15 and 25 ppm) for 24 and 48 h, while untreated cells served as the negative control and colchicine (50 nM)-treated cells as the positive control. Following treatment, cells were harvested, washed with PBS, fixed in chilled methanol, and incubated with RNase A, then stained with PI. The stained cells were analyzed by flow cytometry, and DNA content was used to determine the distribution of cells in the G0/G1, S, and G2/M phases of the cell cycle. All data were acquired under identical instrument settings. All analyses were done using CytExpert software.

### 2.10. Immunofluorescence (IF)

IF was performed by established protocol [33]. In brief, A549 cells (60-70% confluency) grown on sterile glass coverslips were subjected to the indicated ZnONCs treatments, washed with PBS, and fixed with 4% paraformaldehyde for 15 min at room temperature. Cells were permeabilized with 0.1% Triton X-100 for 10 min, blocked with 5% BSA for 1 h, and incubated overnight at 4°C with the phalloidin (Thermo, A30104). After washing, cells were incubated with secondary antibody conjugated to a fluorophore for 1.5 h at room temperature in the dark. Nuclei were counterstained with DAPI (1 µg/mL), then washed 3 times with PBS, and coverslips were mounted using mounting medium. Fluorescence images were acquired using the Olympus FV3000 confocal microscope with identical imaging settings for all experimental groups and analyzed with the Olympus FLUOVIEW Viewer Software.

### 2.11. Apoptosis assay using Annexin V-PI double staining

The Annexin V/PI apoptosis assay was performed to evaluate apoptosis in A549 cells following treatment with B-ZnONCs. A549 cells (60–70% confluent) were treated with or without B-ZnONCs (15 and 25 ppm) for 24 and 48 h, while appropriate unstained and single-/dual-stained controls were included for compensation and gating. After treatment, the cells were collected, washed with 1× PBS and annexin-binding buffer, and stained with Alexa Fluor 488-conjugated AnnexinV (Invitrogen, R37174) and PI according to the manufacturer’s instructions. Following incubation in the dark, samples were analyzed by flow cytometry using fixed instrument settings. Based on Annexin V/PI staining, cells were classified as viable (Annexin V⁻/PI⁻), early apoptotic (Annexin V⁺/PI⁻), late apoptotic (Annexin V⁺/PI⁺), or necrotic (Annexin V⁻/PI⁺), and the percentage of each cell population was determined after appropriate gating for multiple replicates [33].

### 2.12 Immuno-blotting

Protein samples isolated from A549 cell lysates were quantified using the Bradford assay and prepared for electrophoresis by mixing appropriate amounts of protein with 4× SDS-PAGE loading buffer and Milli-Q water. The samples were denatured by heating and separated on 10-12% SDS-polyacrylamide gels with a 5% stacking gel, alongside a molecular weight marker. Electrophoresis was performed, and following separation, proteins were transferred onto PVDF membranes by wet transfer at 300 mA for 100 min at 4°C. For immunoblotting, membranes were blocked with 5% BSA in TBST to prevent non-specific binding and incubated overnight at 4°C with primary antibodies against Bax (CST, 2772), Bcl-2 (CST, 3498), PARP1 (CST, 9542), Caspase-3 (CST, 14220), cleaved Caspase-3 (CST, 9664), Cyclin B1 (CST, 4138), p21 (CST, 2947), p53 (CST, 2527), and β-actin (CST, 8457). After washing, membranes were incubated with HRP-conjugated appropriate secondary antibodies, followed by additional 3 to 4 times TBST washes. Protein bands were visualized using enhanced chemiluminescence (ECL-Thermo, 32106) substrate and detected with an Amersham ImageQuant 800 imaging system to evaluate the expression of apoptosis- and cell cycle-related proteins. Protein band densities were measured by Image J software, taking a minimum of 3 replicates and normalized by experimental controls and loading controls.

### 2.13. ATP production and metabolic stress assay by Seahorse XF 24

To quantify cellular ATP production rate and cellular ATP metabolism in our samples, we used an Agilent Seahorse XF 24 analyser with the Seahorse XF Real-Time ATP Rate Assay Kit. A549 cells are seeded into a 24-well microplate, and on the day of analysis, the confluency is around 70-80 %. We followed the protocol provided with the assay kit. In summary, Seahorse XF assay media containing 10 mM glucose, 2 mM Glutamax, 1 mM sodium pyruvate, and 1 M HEPES to maintain pH 7.4 was added to the seeded cells, then 56 µL oligomycin (Oligo) in port -A & 62 µL Rotenone and Antimycin A (Rot/AA) in port-B of all 24 wells of the microplate were added to achieve the final concentrations 15μM for each, respectively. Basal OCR and ECAR were recorded before sequential injection of Oligomycin and ROT/AA, with a 3-minute mixing, 2-minute wait, and 3-minute read, followed by a repeat cycle. ATP production rates measured by oxidative phosphorylation (mitochondrial ATP) and glycolysis (glycolytic ATP) were calculated using Wave XF24 Agilent Seahorse Analysis software and normalised to total protein content.

### 2.14. Molecular Dynamics Simulations

All-atom MD simulations were performed in GROMACS 2024.3 [34,35] on GPU-accelerated infrastructure using mixed-precision arithmetic with Verlet neighbour lists [36]. Trajectories were analysed with MD Analysis [37,38]; Figures were generated in Python using NumPy [39], matplotlib [40], and SciPy [41].

### 2.15. Membrane Model Construction

A biologically representative *S. aureus* inner-membrane model was built in CHARMM-GUI [42,43], following the lipid-packing protocols of [44]. The bilayer comprised 112 TOCL2 and 338 POPG molecules (1:3 CL:PG, 450 lipids total), consistent with experimental *S. aureus* lipidomics [44–46]. Lipid parameters used CHARMM36 [47]; the system was solvated in TIP3P water [48] with 623 K⁺ and 61 Cl⁻ ions for electrostatic neutrality at physiological ionic strength.

### 2.16. ZnONC Force Field Parameterisation

B-ZnONC (Zn₁₂O₁₂(OH)₄HCOO⁻, 36 atoms, charge −1) was parameterised as detailed in the companion study (Supplement Information-SN1): geometry optimisation and frequency calculations at B3LYP-D3BJ/def2-SVP [48–51] with Grimme’s D3(BJ) dispersion [52,53]; CHELPG charges [54]; bonded terms from the QM Hessian via the Seminario method [55]. Non-bonded Lennard-Jones parameters for surface Zn atoms (ZnSUR, CN=3) were derived from water-probe QM interaction energy scans using the EnDiff decomposition scheme [56–58].

### 2.17. System Assembly

Two systems were built: a standalone membrane control (256,123 atoms: 70,702 lipid, 184,737 water, 684 ion) and a ZnO+membrane system (256,081 atoms: 70,702 lipid, 184,659 water, 684 ion, 36 nanocluster). The nanocluster was positioned 59 Å above the membrane surface and was free to diffuse in water without bias until it reached the lipid interface.

### 2.18. Energy Minimisation and Equilibration

A five-stage protocol was applied to both systems: (i) steepest-descent energy minimisation to F_max < 1000 kJ mol⁻¹ nm⁻¹; (ii) 500 ps NVT heating to 310 K (V-rescale, τT = 2.0 ps; [59]) with heavy-atom position restraints on the ZnO nanocluster; (iii) 100 ps NVT equilibration (V-rescale, τT = 0.1 ps, restraints retained); (iv) 500 ps NPT equilibration (C-rescale barostat, τP = 5.0 ps, 1.0 bar, compressibility 4.5×10⁻⁵ bar⁻¹; [60], restraints retained); (v) production runs as described in Section 2.14.

#### 2.18.1. Quantum Mechanical Dataset Generation for MLIP Development

A transferable MLIP was trained on QM reference data spanning three configurational manifolds: (i) intrinsic ZnO perturbations, (ii) ZnO-water, and (iii) ZnO-dimethyl phosphate (DMP) interactions - DMP serving as a tractable phosphate-headgroup surrogate.

#### 2.18.2. Intrinsic ZnO dataset

Wigner-distribution normal-mode sampling (from ORCA Hessians) generated 500 thermally perturbed structures across 100 K (100), 300 K (250), and 500 K (150) - elevated temperatures used only to broaden configurational diversity, not to represent physiological conditions. Low-frequency (<50 cm⁻¹) and imaginary modes were excluded; RMS displacement filtering retained perturbations within 0.05–0.25 Å.

#### 2.18.3 ZnO-water/DMP dataset

Hybrid sampling combined structured coordination-guided placement (∼70%) with stochastic orientational sampling (∼30%), targeting coordination (2.0–3.2 Å), hydrogen-bonding (1.6–2.3 Å), and short-range repulsive (1.6–2.0 Å) regimes, plus ±0.10 Å positional perturbations. Steric clashes (<1.2 Å) were excluded; seed fixed at 42.

#### 2.18.4 QM reference calculations

All calculations used ORCA with B97-3c/CPCM, analytical gradients (EnGrad), and TightSCF convergence (charge = −1, multiplicity = 1). Energies/forces were converted to eV and eV/Å and compiled into MACE-compatible extxyz datasets within a non-periodic 50×50×50 Å cell.

#### 2.18.5 Quality control

Filtering excluded failed terminations, corrupted files, and 3σ energy/10.0 eV/Å force outliers. The final dataset (seed 42, 90:10 split) comprised 847 configurations (763 training, 84 validation).

### 2.19. MACE–LoRA Machine-Learning Potential Training

The MLIP used the MACE framework [19], fine-tuned from the MACE-MP-0b medium foundation model [61]; 89 elements; --foundation_model=“medium”, MACE v0.3.15) via LoRA [20]; r = 8, α = 16). The architecture used two interaction layers (correlation order 3, body order 4), spherical harmonics to l = 3, and a 6.0 Å radial cutoff (12.0 Å effective receptive field). Base model: 5,384,191 parameters; with LoRA adapters: 5,449,859 (65,668 additional). Multi-head replay fine-tuning [61] preserved foundational knowledge via a replay head on 10,000 Materials Project structures. Training used Adam/AMSGrad (Reddi et al., 2018; lr = 1×10⁻³, batch size 4, weight decay 5×10⁻⁷, gradient clipping 10.0, EMA decay 0.99) with ReduceLROnPlateau scheduling. Isolated atomic reference energies: H +103.642, C +32.002, O −228.856, P +25.890, Zn −237.342 eV. The optimal checkpoint (epoch 81) gave validation RMSE of 3.18 meV/atom (energy) and 6.93 meV/Å (force); production used the uncompiled zno_water_dmp_lora_v4 weights (Supplement Information-SN2).

### 2.20. MLIP-Based Interfacial Contact Analysis

Representative interfacial configurations were extracted from the equilibrated region of the molecular dynamics trajectory. For each trajectory frame, the minimum nanoparticle–membrane contact distance was defined as the smallest pairwise distance between any Zn atom of the ZnONC and any phosphate-group atom (P, O11–O14) of POPG or TOCL2 lipids under periodic boundary conditions, calculated using the MDAnalysis distance_array routine. The resulting minimum-distance trajectory was used to monitor the nanoparticle approach, identify the transition from diffusive approach to persistent membrane adsorption, and generate the distance distributions used for subsequent analyses. Zn–phosphate contact frequencies were quantified using a 0.5 nm distance cutoff.

The free-energy landscape was reconstructed by Boltzmann inversion of the post-contact minimum-distance distribution (t ≥ 16.2 ns) according to G(r) = −kBT ln P(r) using 150 histogram bins spanning 0–2.0 nm followed by Gaussian smoothing (σ = 2 bins) [62]. The resulting potential of mean force (PMF) was referenced to its minimum, and the basin depth was reported as ΔG_confine, representing the thermodynamic stabilization associated with confinement of the nanocluster at the membrane interface rather than an absolute standard binding free energy.

Candidate membrane-contact geometries were screened according to four criteria: (i) persistence of Zn–phosphate coordination, (ii) local structural stability, (iii) absence of periodic-image artefacts, and (iv) preservation of chemically realistic coordination geometry following subsystem preparation. The representative equilibrium configuration selected for subsequent analysis exhibited a minimum nanoparticle-membrane contact distance of 0.278 nm and corresponded to the dominant membrane-bound state sampled within the PMF minimum rather than the instantaneous closest-contact geometry. After removal of periodic-image duplicates and overlapping atoms, the extracted subsystem comprised 422 atoms, including the ZnO nanocluster and the coordinating phospholipid headgroup environment. Single-point MLIP calculations were then performed to evaluate the interaction energy,

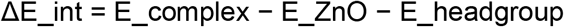

where all energies were evaluated at the identical extracted geometry without further structural relaxation. This quantity represents a single-point interaction energy and should not be interpreted as an MM-PBSA, alchemical, or quantum-mechanical binding free energy. MLIP calculations also provided per-atom force vectors and identified the first coordination shell as oxygen atoms located within 3.0 Å of the interfacial Zn centre. All production calculations were performed using the selected zno_water_dmp_lora_v4 checkpoint in float32 precision on an NVIDIA L40S GPU [19,20,62].

### 2.21. Production

Molecular Dynamics Production runs used NPT at 310 K/1 bar for 50 ns (dt = 0.0005 ps, leap-frog). Temperature was controlled independently for the ZnO cluster and the rest of the system (V-rescale, τT = 0.1 ps); pressure via Parrinello–Rahman (τP = 5.0 ps; [63]). Electrostatics used PME (cutoff 1.2 nm; [64]); van der Waals used a force-switched cutoff (1.0–1.2 nm); bonds constrained with LINCS [65,66]; dispersion corrections applied (EnerPres).

### 2.22. Structural and Dynamic Analysis

APL was computed via gmx energy/GridMAT-MD [67]; bilayer thickness from P–P distances via FATSLiM [68]; deuterium order parameters (Sᴄᴅ) via order_parameters.py [69]; lateral diffusion via MSD/Einstein relation with COM-motion removal.

### 2.23. Statistical Analysis

Post-contact onset (t_onset) was defined as the first trajectory frame after which at least one Zn–phosphate contact (0.5 nm cutoff) remained continuously present for ≥1 ns, giving t_onset = 16.2 ns. This time point was used to define the pre-contact and post-contact phases for all subsequent analyses. Observables were block-averaged over 5 ns windows per phase. Comparisons (pre- vs. post-contact; ZnO-treated vs. control) used Welch’s two-sample t-test; significance was set at p < 0.05, values reported as mean ± SD. Wet-lab experiments (n = 3 independent replicates, mean ± SEM) were analysed by One-way/Two-way ANOVA test, followed by Dunnett’s multiple comparison tests to determine the significant difference between the untreated control and the treatment groups in GraphPad Prism 8.0.2; p < 0.05 was considered significant.

## 3. Results

### 3.1. Synthesis and Physicochemical Characterization of B-ZnONCs

B-ZnONCs were synthesised via a green precipitation route using the aqueous petal extract of *Cascabela thevetia* as a reducing and capping agent (Fig. S1). The UV-Vis absorption spectrum showed a distinct excitonic shoulder at ∼362 nm (Fig. 1A), consistent with characteristic ZnO absorption in this region. The corresponding Tauc plot, derived from the full absorption spectrum, produced a direct optical band gap of 3.7 eV (Fig. 1B) via linear extrapolation of the (αhν)² vs hν plot to the x-intercept, blue-shifted from the bulk ZnO band gap of 3.37 eV [70,71]. The modest offset between the excitonic shoulder position and the Tauc-derived onset reflects the fact that the shoulder marks a localised excitonic transition, whereas the Tauc extrapolation captures the fundamental interband absorption edge. X-ray diffraction analysis confirmed a phase-pure hexagonal wurtzite structure indexed to ICDD PDF 00-036-1451, with a dominant (101) reflection indicating preferential crystal growth along this plane (Fig. 1C). The average crystallite size, estimated from the XRD line broadening using the Scherrer equation, was found to be 11.04 nm-a dimension below 20 nm, consistent with the observed band-gap widening. As this value lies close to the upper boundary typically associated with quantum confinement in ZnO (exciton Bohr radius ≈2.34 nm), a partial contribution of confinement effects to the optical blue shift cannot be excluded, alongside surface and defect-state contributions. Energy-dispersive X-ray spectroscopy confirmed the elemental dominance of Zn and O, with only minor signals of carbon, calcium, and sulphur attributable to residual surface-bound phytochemicals (Fig. 1D).

**Figure 1.**
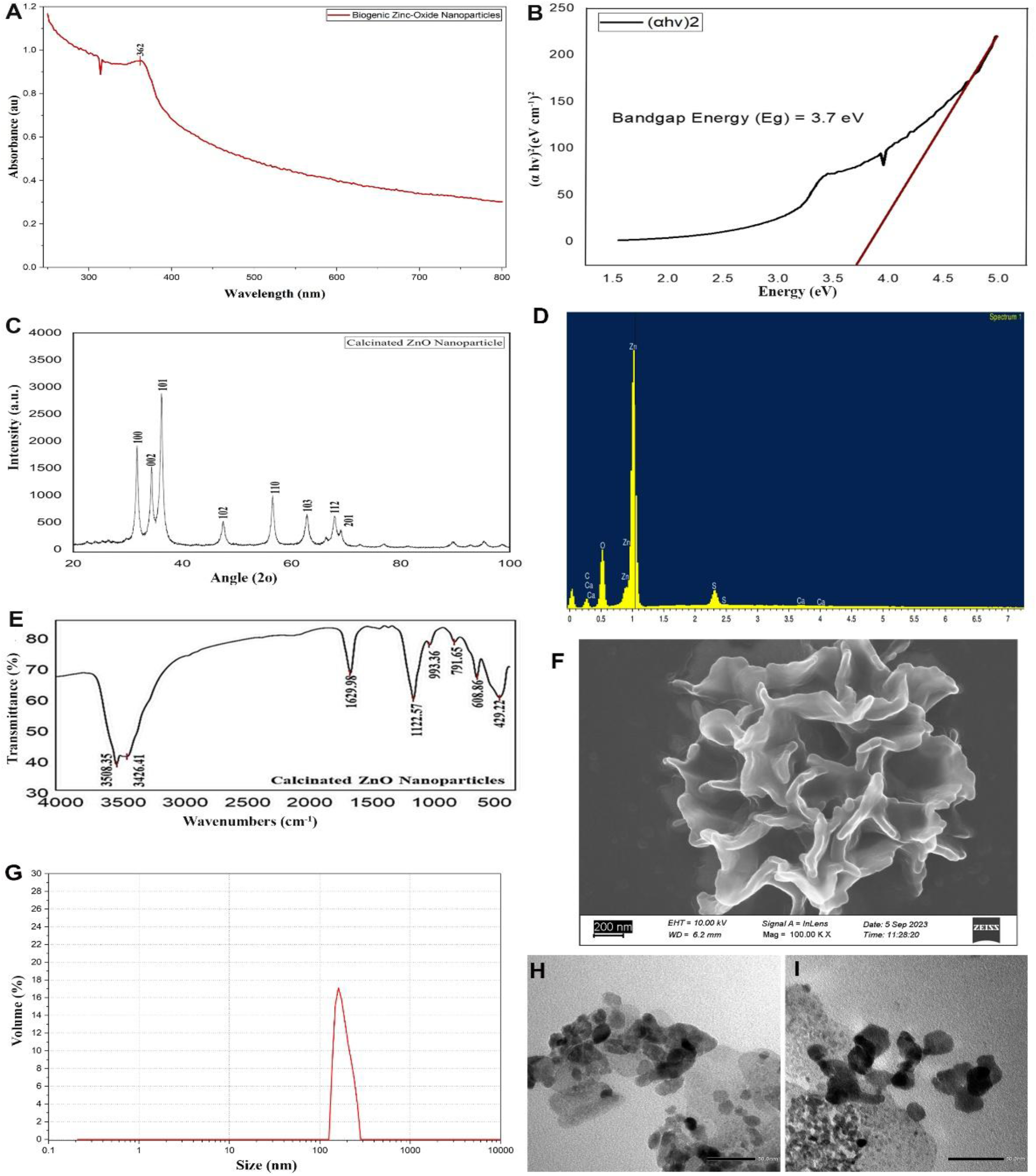
Physicochemical, morphological, and functional group characterization of synthesised B-ZnONCs. (A) UV–visible absorption spectrum showing the characteristic absorption edge of ZnONCs. (B) Tauc plot versus photon energy used for the determination of the optical band gap, estimated to be approximately 3.7 eV. (C) X-ray diffraction (XRD) pattern of ZnONCs indicating a crystalline hexagonal wurtzite structure; the inset shows the standard ZnO diffraction pattern (JCPDS No. 36-1451) for comparison. (D) Energy-dispersive X-ray (EDX) spectrum confirming the elemental composition with dominant peaks corresponding to zinc and oxygen. characterization of synthesized ZnONCs. (E) FTIR spectrum of calcined ZnONCs indicating the presence of functional groups involved in nanoparticle formation and stabilization, along with characteristic Zn-O stretching vibrations in the lower wavenumber region. (F) SEM micrograph showing the surface morphology and aggregated flower-like nanosheet-assembled morphology of ZnONCs (Scale Bar=200 nm). (G) Dynamic light scattering (DLS) data analysis showing the mean size of ZnONCs in nm. (H-I) TEM images illustrating nanoscale particle size, shape, and distribution of ZnONCs (Scale Bar=50 nm).

Qualitative phytochemical screening of the aqueous petal extract confirmed the presence of key metabolite classes plausibly involved in Zn²⁺ reduction and subsequent nanoparticle capping (Table S1). FTIR spectroscopy of the parent petal extract confirmed the diagnostic functional-group fingerprint of these phytoconstituents (Fig. S2). The calcined nanoparticles retained the corresponding O–H, C=O, and C–O signatures, with the addition of diagnostic Zn-O lattice stretching modes at 791.65, 608.86, and 429.22 cm⁻¹ (Fig. 1E), confirming retention of the biogenic surface chemistry through nanoparticle formation. FE-SEM imaging revealed a hierarchical, flower-like morphology composed of interconnected, wrinkle-edged nanosheets (Fig. 1F), a self-assembled architecture consistent with phytochemical-directed nucleation and growth [70–73]. The hydrodynamic diameter of the particles, determined by dynamic light scattering, was 246.48 nm (PDI = 0.168) (Fig. 1G), which was substantially larger than, and not directly comparable to, the 11.04 nm crystalline core size obtained from XRD, since DLS reports the solvated, phytochemical-capped particle in dispersion rather than the crystalline core alone. The corresponding zeta potential was −27.63 ± 1.13 mV (Fig. S3), indicating a moderately negative surface charge consistent with a phytochemical-capped particle surface and suggestive of adequate electrostatic stabilisation against aggregation in aqueous dispersion. TEM imaging at higher resolution confirmed an aggregated, quasi-spherical nanoparticle morphology (Fig. 1H-I). Collectively, these findings characterise the biosynthesised/green ZnONCs as possessing a crystalline wurtzite core (∼11 nm) decorated by a chemically heterogeneous, phytochemical-derived surface. The surface chemistry, whose role in governing the nanocluster’s coordination behaviour at the lipid membrane interface is examined computationally in Section 3.3.

### 3.2. Antimicrobial Activity and Anticancer Property of B-ZnONCs

#### 3.2.1 MIC/MBC Determination and Agar Well Diffusion Assay

The antibacterial activity of B-ZnONCs was evaluated by determining the minimum inhibitory concentration (MIC) and minimum bactericidal concentration (MBC) against *Staphylococcus aureus* and *Escherichia coli*. The nanoparticles exhibited MIC and MBC values of 750 ppm and 750 ppm, respectively, against *S. aureus*, and 1000 ppm and 1250 ppm, respectively, against *E. coli*. These results indicate that the B-ZnONCs possess effective antibacterial and bactericidal activity against both Gram-positive and Gram-negative bacteria, with slightly greater potency observed against *S. aureus*. The antibacterial efficacy was further confirmed by agar well diffusion assay (Fig. 2A-B). B-ZnONCs showed distinct inhibition zones against both bacterial strains, and the diameter of the inhibition zone was found to increase gradually with an increase in concentration of B-ZnONCs. The diameter of the inhibition zones at the highest concentration tested was 8.33 ± 0.47 mm for *S. aureus* and 3.33 ± 0.58 mm for *E. coli*, confirming clear concentration-dependent bactericidal activity (Fig. 2C). Notably, *S. aureus* was more susceptible than *E. coli* (indicated by its relatively larger inhibition zones).

**Figure 2.**
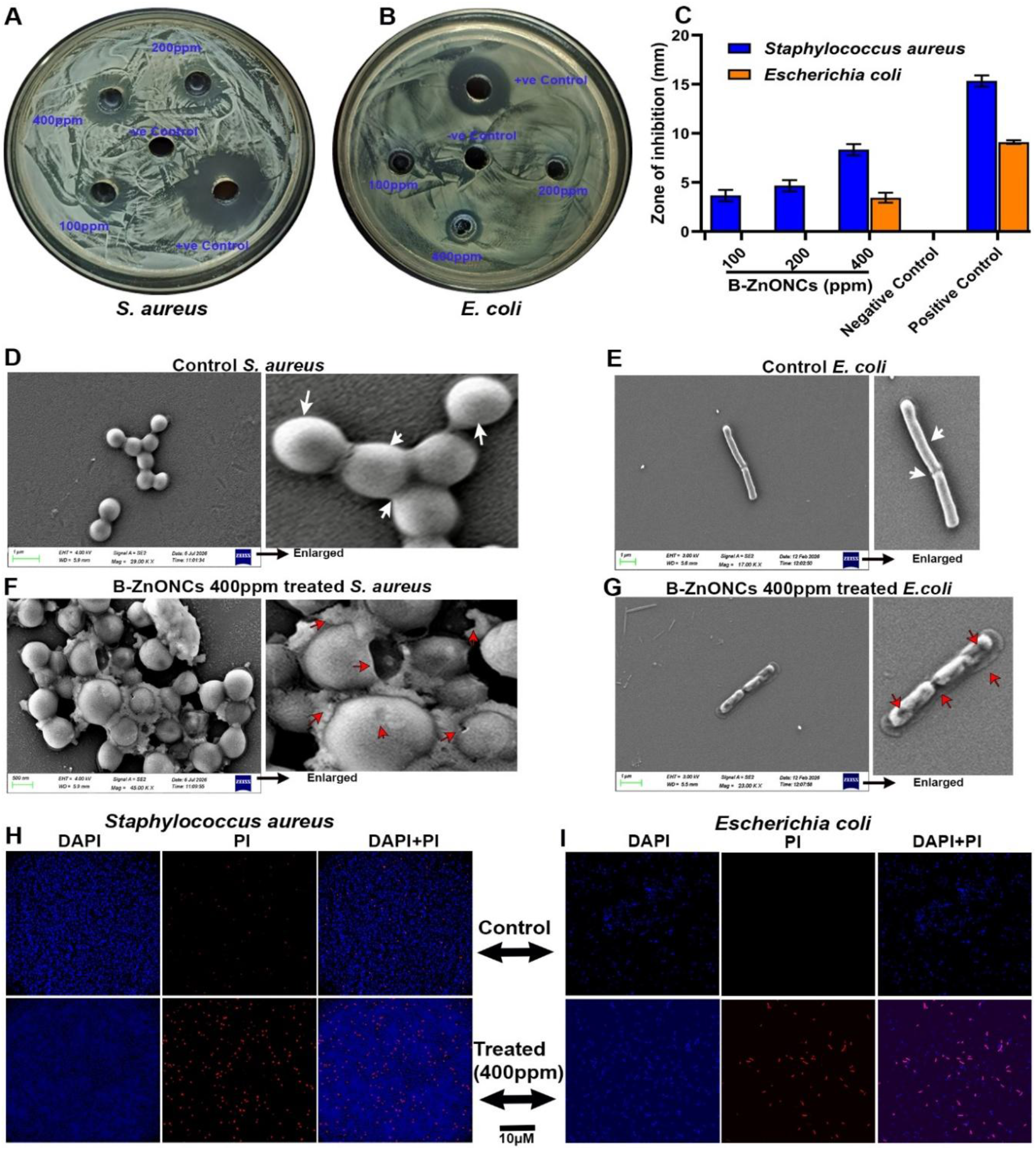
Antibacterial activity and antibacterial mechanism of B-ZnONCs. (A-B) Agar cup diffusion assay showing the antibacterial activity of B-ZnONCs against Staphylococcus aureus and Escherichia coli, respectively. (C) Inhibition zone diameters (mean ± SD, n = 3) of B-ZnONCs *S. aureus* and *E. coli* at different concentrations. (D-E) FE-SEM images showing control *S. aureus* and *E. coli* structure with smooth and intact membranes, including undamaged cellular junctions, respectively (white arrows). Scale Bar= 1μm. (F-G) FE-SEM images showing B-ZnONCs-treated *S. aureus* (Scale Bar= 500 nm) and *E. coli* (Scale Bar= 1μm) exhibit cellular membrane damage and distorted surface with dented cellular junctions (red arrows). (H-I) DAPI/PI fluorescence staining showing membrane integrity of control and B-ZnONCs-treated bacterial cells, showing PI entry due to the leaky bio-membrane of *S. aureus* and *E. coli*.

#### 3.2.2 Analysis of Bacterial Membrane Damage by the exposure of B-ZnONCs

To investigate the antibacterial mechanism, morphological changes in *S. aureus* and *E. coli* were examined by field-emission scanning electron microscopy (FE-SEM). Untreated cells retained their typical smooth, normal morphology with intact cell surfaces. In contrast, nanoparticle-treated cells exhibited evident surface roughening, membrane deformation, shrinkage, and partial collapse of the cell structure, together with the attachment of B-ZnONCs to the bacterial surface. These observations indicate severe disruption of the bacterial cell envelope following exposure to nanoparticles (Fig. 2D-G). The membrane-disruptive effect was further confirmed by DAPI/PI dual staining. Untreated cells exhibited strong DAPI fluorescence with negligible PI staining, indicating intact cell membranes. Conversely, B-ZnONC-treated cells showed a marked increase in PI-positive fluorescence while retaining DAPI staining, demonstrating increased membrane permeability and allowing PI to penetrate and bind intracellular nucleic acids (Fig. 2H-I). The combined SEM and PI-fluorescence results suggested that the direct interaction of B-ZnONCs with the bacterial surface of both Gram-positive and Gram-negative bacteria leads to membrane damage, increased permeability, and ultimately bacterial cell death.

### 3.3 Dose and Time-Dependent Cytotoxicity of B-ZnONCs in cancer and normal cell lines

The antiproliferative activity of B-ZnONCs was quantitatively assessed in A549, HCT-116 and normal BEAS-2B cells using the MTT assay. B-ZnONCs induced a marked reduction in cellular metabolic activity in both concentration and time-dependent manner across a range of 10–50 ppm of B-ZnONCs. The IC_50_ values in A549 cells were determined to be 29.21 ± 1.67 ppm at 24 h, 26.44 ± 0.4 ppm at 48 h, and 24.45 ± 0.52 ppm at 72 h (Fig. 3A). In comparison, the IC₅₀ values in normal bronchial epithelial cells, BEAS-2B, were 29.33 ± 0.51 ppm at 24 h and 26.65± 0.52 ppm (48 h), respectively (Fig. S4) showing comparatively similar tolerance towards B-ZnONCs, but providing no clear evidence of pronounced cancer-cell selectivity. Moreover, the IC₅₀ values of B-ZnONCs in HCT-116 colon cancer cells were 33.45 ± 0.50 ppm (24 h) and 28.54 ± 0.46 ppm (48 h), respectively (Fig. S4). HCT-116 cells showed lower sensitivity to B-ZnONCs than the lung cancer-derived cell models, prompting us to perform further experiments with A549 cells. Notably, even at the lowest tested concentration (10 ppm), a consistent decline in viability was observed at 48 and 72 h, underscoring the nanoparticles’ sustained bioactivity. These findings establish B-ZnONCs as potent cytotoxic agents for cancer cells with kinetic profiles favourable for further mechanistic investigation. Significant cytotoxicity in A549 cells was observed after 48 h of exposure; therefore, this time point was selected, with 2 doses of B-ZnONCs below their IC50 concentrations, for subsequent mechanistic experiments and assays.

**Figure 3.**
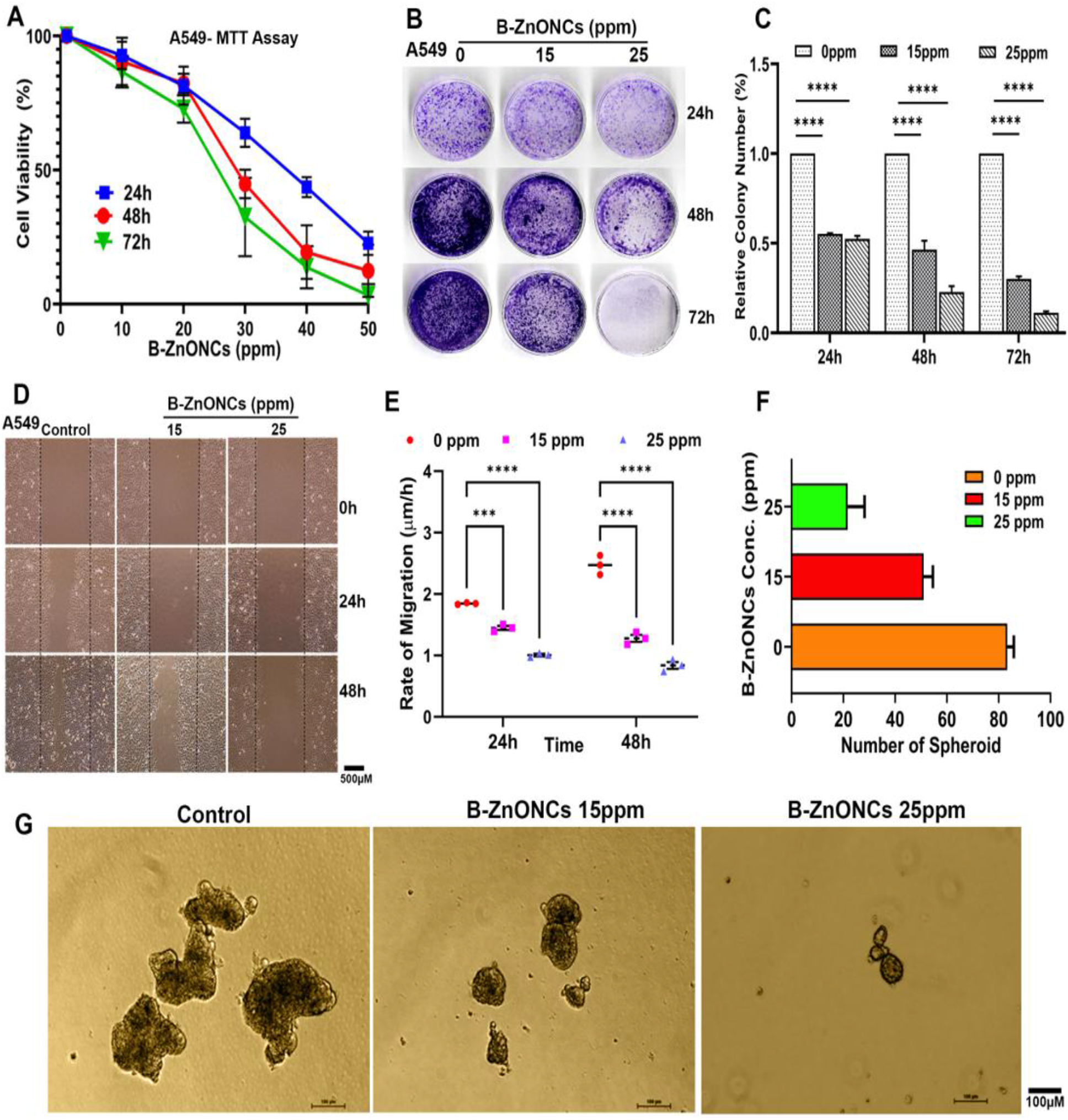
B-ZnONCs inhibit dose- and duration-dependent oncogenic potential in A549 cells. (A) Cell viability of A549 cells treated with different concentrations of B-ZnONCs (0–50 ppm) for 24, 48, and 72 h, as determined by the MTT assay. (B) Representative images of colony formation assay showing the effect of B-ZnONCs (0, 15, and 25 ppm) on the clonogenic survival of A549 cells after 24, 48, and 72 h of treatment. Crystal violet staining indicates a marked reduction in colony formation (C) Quantitative analysis of relative colony number from the clonogenic assay. Data demonstrate significant inhibition of colony formation in B-ZnONCs-treated groups compared with the untreated control. Statistical significance is indicated by **** (p < 0.0001). (D) Representative wound-healing (scratch) assay images showing the migration of A549 cells treated with control, 15, and 25 ppm B-ZnONCs at 0, 24, and 48 h. B-ZnONCs markedly inhibited wound closure. Scale bar = 500 μm. (E) Quantification of cell migration rate/hour (μm/h) from the wound-healing assay at 24 and 48 h, showing B-ZnONCs treatment significantly reduced migration in a concentration-dependent manner (*** p < 0.001; **** p < 0.0001). (F) Quantitative analysis of spheroid number following treatment with B-ZnONCs. After 15 days of treatment, the number of viable spheroids was significantly reduced in a concentration-dependent manner compared with the untreated control. (G) Representative inverted microscopic images of A549 lung-spheroids treated with 0, 15, and 25 ppm B-ZnONCs, showing progressive disruption and reduction in spheroid size with increasing nanoparticle concentration. Scale bar = 100 μm.

#### 3.3.1 B-ZnONCs suppress the oncogenic potential of A549 cells

To evaluate durable anti-proliferative effects beyond acute cytotoxicity, a clonogenic survival assay was performed, demonstrating profound suppression of long-term proliferative capacity. Exposure of A549 cells to B-ZnONCs for 24, 48, or 72 h resulted in a profound and significant reduction in both colony number and size. Subsequently, the persistence of this effect beyond acute exposure to B-ZnONCs revealed that even at low nanoparticle concentrations, the dose abolished long-term reproductive capacity, indicating that exposure to B-ZnONCs inflicts damage that cells cannot simply recover from once the nanoparticles are withdrawn (Fig. 3B-C). Given that metastatic dissemination is a critical determinant of cancer lethality, we further assessed the impact of B-ZnONCs on cell migration using a standardized wound-healing assay. Control A549 cells demonstrated near-complete wound closure (≈90%) within 48 h, reflecting their intrinsic high migratory capacity. In contrast, B-ZnONC-treated cells exhibited severely impaired wound closure, with a statistically significant reduction in migration rate as quantified by the percentage of wound area remaining (Fig. 3D-E). Furthermore, we assessed 3D spheroid cultures of A549 cells with or without B-ZnONC treatment (15 and 25 ppm, respectively). After 15 days of culture in specialised spheroid media, we found that both the size and number of lung spheroids were significantly reduced in the treated groups, indicating that the B-ZnONCs have substantial inhibitory effects on multicellular lung-spheroid formation and the stemness of A549 lung carcinoma cells. Since spheroids more closely mimic the tumor-microenvironment, architecture and drug resistance observed in solid tumors, these findings strongly suggest that B-ZnONCs effectively suppress tumor growth under physiologically relevant conditions (Fig. 3F-G). Collectively, these data demonstrate that B-ZnONCs not only suppress proliferation and clonogenic survival but also interfere with metastatic characteristics and the stemness properties of A549 lung carcinoma cells.

### 3.4. Mechanistic Basis of Membrane Adsorption: A Candidate Zn–Phosphate Coordination Motif

Despite having demonstrated that B-ZnONCs exert potent antibacterial activity against *S. aureus* and *E. coli* (Section 3.2), with overt membrane damage (Section 3.2.2), and inhibit oncogenic potential in A549 lung carcinoma cells (Section 3.3), we next sought to identify the molecular basis underlying this cross-kingdom bioactivity. Because the observed bacterial membrane disruption indicated that direct nanoparticle-lipid interaction was a plausible common mechanism. Thus, next, we investigated whether the B-ZnONCs interact with lipid membrane components at the atomistic level.

To determine the molecular basis of the cross-kingdom bioactivity described in Sections 3.2 and 3.3, 50 ns all-atom molecular dynamics simulations were carried out with the functionalized B-ZnONCs; Zn12O12(OH)4HCOO- interacting with a *S. aureus*-like anionic membrane composed of TOCL2 and POPG lipids in a 1:3 molar ratio [44,47]. The nanocluster was positioned 59 Å above the membrane surface and was free to diffuse in water without bias until it reached the lipid interface. In the first simulation phase (0-16.2 ns) the nanocluster was freely diffusive, showing only temporary long-range electrostatic interactions with the membrane surface. A sharp adsorption transition took place at ca. 16.2 ns (Fig. 4A), characterised by a sudden decrease of the minimum nanoparticle-membrane contact distance, and by the simultaneous formation of persistent Zn-phosphate coordination contacts. The absolute minimum trajectory of the instantaneous nanocluster–membrane contact was 0.192 nm after adsorption, defined as the smallest pairwise distance between any Zn atom of the nanocluster and any phosphate-group atom observed during the simulation. The number of Zn-phosphate contacts rapidly increased to a post-contact average of 33.6 (maximum 81) and stabilised for the next ∼35 ns without spontaneous desorption (Fig. 4B). The separation of ZnO-upper leaflet decreased sharply at the adsorption transition and remained stable during the membrane-bound phase (Fig. S5). The minimum nanoparticle-membrane contact-distance distribution reconstructed from the equilibrated post-contact trajectory (t ≥ 15 ns) yielded a PMF profile with an adsorption basin centred at 0.217 nm (Fig. 4C; Fig. S6), corresponding to a confinement free energy of ΔG_confine = −69.0 kJ mol⁻¹ (26.8 k_BT at 310 K). The value 0.192 nm represents the absolute instantaneous minimum sampled transiently within the post-contact trajectory, whereas 0.217 nm corresponds to the Boltzmann-weighted equilibrium position of the PMF basin.

**Figure 4.**
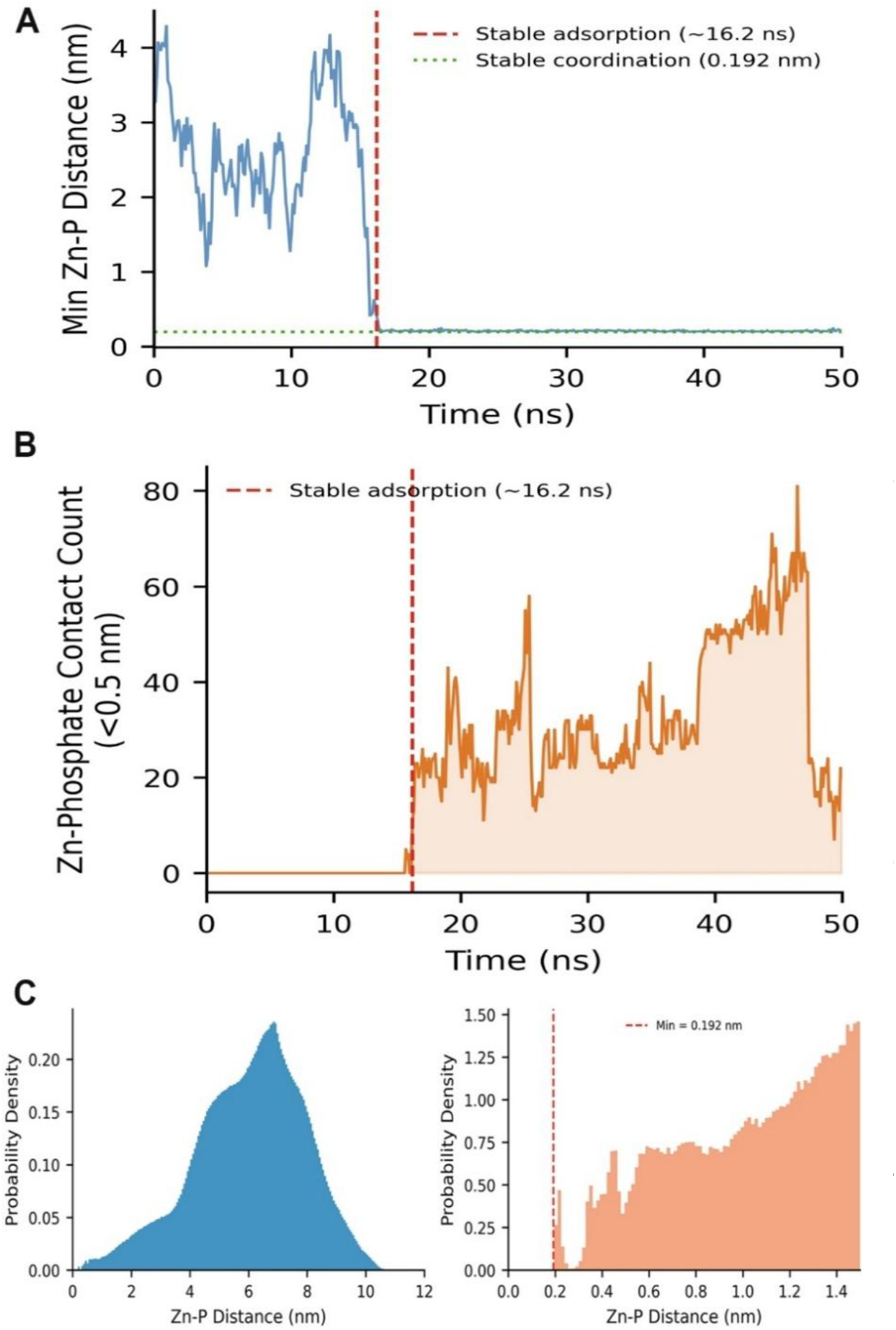
Time-resolved molecular dynamics analysis of ZnO–membrane coordination. (A) Minimum nanoparticle–membrane contact distance (smallest pairwise distance between any Zn atom and any phosphate-group atom) during the simulation. The red dashed line marks the onset of persistent membrane adsorption (∼16.2 ns), and the green dashed line indicates the absolute trajectory minimum (0.192 nm). (B) Number of Zn–phosphate contacts (cutoff <0.5 nm) as a function of time. (C) Distributions of the minimum nanoparticle–membrane contact distance for the complete trajectory (left) and the post-adsorption interval (right).

The corresponding radial distribution function exhibited a pronounced first peak at 0.345 nm, indicating a well-defined Zn–phosphate contact shell (Fig. S7). Representative equilibrium structures extracted from the PMF minimum were evaluated using the LoRA-adapted MACE machine-learning interatomic potential trained against B97-3c/CPCM reference data (RMSE_F = 6.93 meV Å⁻¹; Fig. S8; Table S2). The configuration at frame 190 (t = 19 ns; minimum nanoparticle–membrane contact distance = 0.278 nm) was selected for mechanistic analysis based on persistent coordination, structural stability, the absence of periodic-image artefacts, and chemically realistic coordination geometry. Zn [7] was identified as the principal membrane-contact site (Table 1).

**Table 1.** Coordination shell of the contact surface atom Zn [7] (MACE-LoRA, frame 190, t = 19 ns).

| Bond | Distance (Å) | Origin | Interpretation |
|---|---|---|---|
| Zn[7]–O[8] | 1.899 | ZnO lattice oxygen | Native lattice bond |
| Zn[7]–O[9] | 2.141 | ZnO lattice oxygen | Native lattice bond |
| Zn[7]–O[1] | 2.168 | ZnO lattice oxygen | Native lattice bond |
| Zn[7]–O[374] | 2.359 | Phosphate O of P[373] | Candidate coordination contact |
| Zn[7]–O[375] | 2.361 | Phosphate O of P[373] | Candidate coordination contact |
| Zn[7]–O[23] | 2.388 | Surface hydroxyl/lattice oxygen of the ZnO nanocluster | Native lattice bond (retained) |

Carbon-specific deuterium order parameters (|S_CD|), membrane thickness, and area per lipid (APL) were evaluated separately for the global bilayer and for the local region beneath the nanoparticle contact footprint across pre-contact (0–15 ns), post-contact (15–50 ns), and membrane-only control conditions. For the POPG sn1 acyl chain, |S_CD| values were lower in the post-contact interval than in the pre-contact interval, with the largest reduction at headgroup-proximal carbons (C2–C3) diminishing progressively toward the chain terminus. For the sn2 acyl chain, differences among the three conditions were smaller overall, with marginally higher post-contact |S_CD| values relative to pre-contact values near the double-bond region (C9–C10) (Fig. 5A). Global membrane thickness was 3.76 ± 0.05 nm (control), 3.76 ± 0.05 nm (pre-contact), and 3.72 ± 0.04 nm (post-contact). Local membrane thickness beneath the contact footprint was 3.76 ± 0.14 nm (control), 3.68 ± 0.13 nm (pre-contact), and 3.68 ± 0.18 nm (post-contact). Global APL was 0.851 ± 0.011 nm² (control), 0.844 ± 0.010 nm² (pre-contact), and 0.855 ± 0.009 nm² (post-contact). Local APL was 1.101 ± 0.113 nm² (control), 1.156 ± 0.157 nm² (pre-contact), and 1.262 ± 0.160 nm² (post-contact) (Fig. 5B, Table S3). In the isolated nanocluster, Zn[7] adopts a tetrahedral coordination environment with four native lattice oxygen ligands. Upon membrane adsorption, Zn[7] retained all four native oxygen lattice ligands and simultaneously recruited two phosphate oxygen atoms (O[374] and O[375]) from phospholipid P[373], producing a six-coordinate geometry (Table 1; Fig. 5C). Retained Zn-O lattice bond distances ranged from 1.899 to 2.388 Å; the newly formed Zn–O(phosphate) distances were 2.359 Å (Zn[7]–O[374]) and 2.361 Å (Zn[7]–O[375]). No displacement of native lattice ligands was observed. Single-point energy decomposition at the frame 190 geometry gave ΔE_int = −112.6 kJ mol⁻¹ — computed on the frozen, unsolvated 422-atom subsystem, with no relaxation. This is not directly comparable to ΔG_confine = −69.0 kJ mol⁻¹, which comes from Boltzmann-inverting the distance distribution over the full 34 ns of solvated post-contact trajectory. The +43.6 kJ mol⁻¹ gap between them (Fig. 5C) is therefore not a clean TΔS, a part of it is genuine entropic cost from partial dehydration of the Zn²⁺ shell, and part is simply the effect of stripping out water, ions, and the bilayer for the ΔE_int calculation. Disentangling the two would need ensemble-averaged ΔE_int over many bound-state frames in the full solvated system.

**Figure 5.**
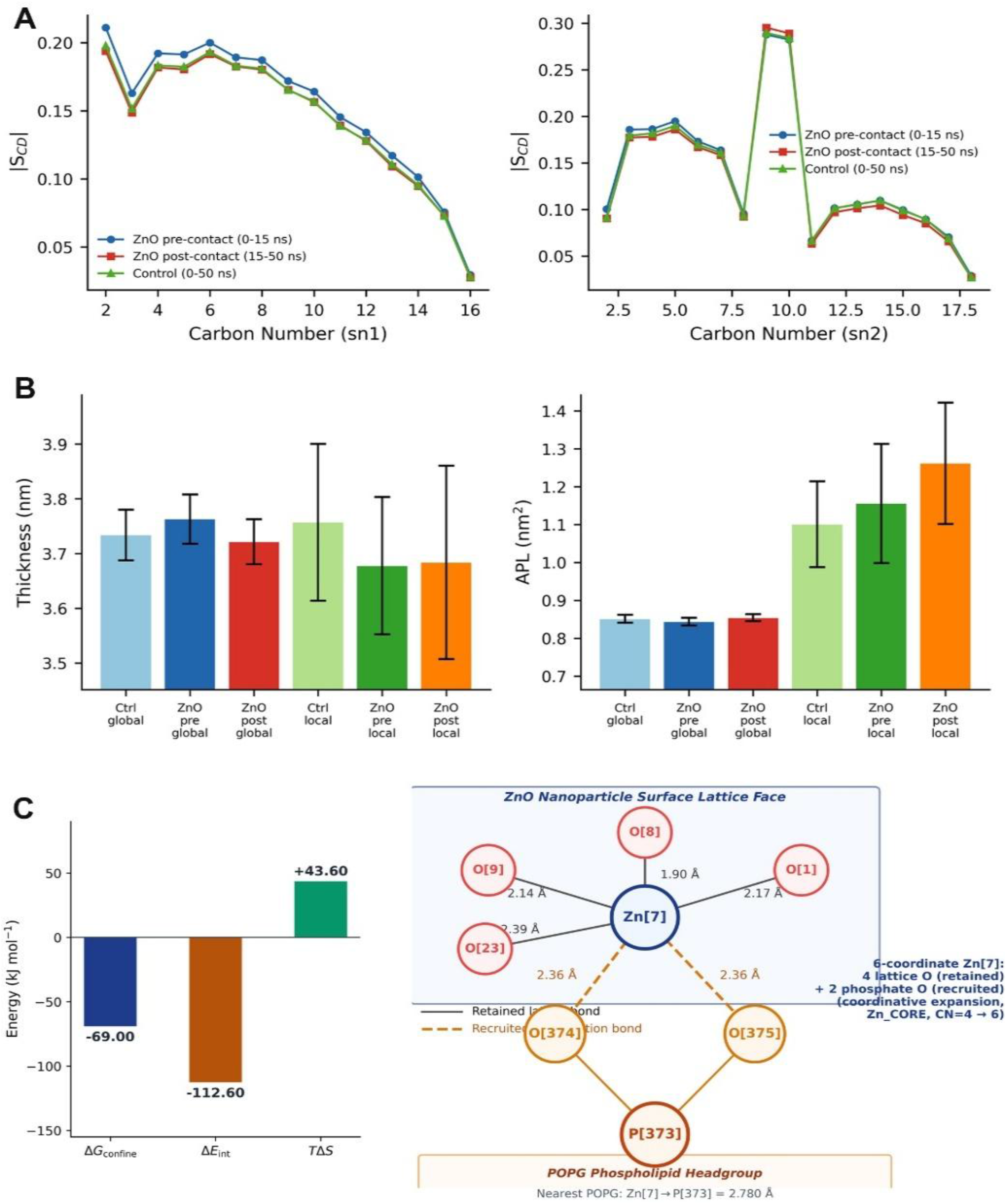
Local membrane perturbation induced by ZnO nanocluster adsorption. (A) Carbon-specific deuterium order parameters (|SCD|) of the POPG sn1 and sn2 acyl chains before ZnO contact (0–15 ns), after adsorption (15–50 ns), and in the standalone membrane control. (B) Global and local membrane thickness (left) and area per lipid (APL, right) before contact, after adsorption, and in the control membrane (mean ± SD). (C) PMF-derived confinement free energy (ΔG_confine) and MLIP-derived single-point interaction energy (ΔE_int) at the representative post-adsorption geometry, with their numerical difference shown for reference (left), alongside the representative Zn–phosphate coordination geometry (right).

### 3.5 Experimental Validation of Membrane and Cytoskeletal Disruption in A549 cells via B-ZnONCs

Despite having established that B-ZnONCs induce membrane damage in *S. aureus* and *E. coli* (Section 3.2.2) and that the MD simulations predict a coordination-driven membrane adsorption mechanism (Section 3.4), we next sought to determine whether the same membrane-directed mechanism operates in mammalian systems. This transferability is plausible because both bacterial and cancer cell membranes are enriched in anionic phospholipids, which can serve as Lewis-base donors for surface Zn²⁺ centres [1,74]. Accordingly, we examined ultrastructural and cytoskeletal changes in A549 cells following exposure to B-ZnONCs. The computational prediction was corroborated experimentally. The ultrastructural alterations following B-ZnONCs exposure were examined using FE-SEM. Untreated control A549 cells displayed typical epithelial morphology with smooth, continuous plasma membranes and intact cellular contours (Fig. 6A). In contrast, A549 cells treated with B-ZnONCs (25 ppm) exhibited pronounced morphological aberrations, including extensive surface roughening, membrane blebbing, and the formation of distinct nanopores (Fig. 6B). These features are consistent with severe disruption of membrane integrity, which may facilitate nanoparticle internalization and exacerbate cellular injury. Molecular interaction studies demonstrated a strong association between B-ZnONCs and bacterial POPG (Fig. 5A-C), suggesting a preferential interaction with the negatively charged phospholipid domains of mammalian cell membranes, too. To test this experimentally, we performed immunofluorescence staining of A549 cells with or without B-ZnONCs treatment using phalloidin, which specifically binds filamentous actin (F-actin). The interaction of B-ZnONCs is likely to perturb membrane packing and alter the local physicochemical properties of the lipid bilayer. Yet, B-ZnONCs treatment induced significant alterations in plasma membrane lipid organization, accompanied by marked disruption of the actin cytoskeleton. Consistent with membrane remodelling, F-actin revealed extensive cytoskeletal disorganisation in treated cells compared with untreated control A549 cells. Control cells exhibit well-organised F-Actin, prominent stress fibres, and well-connected cell-cell interaction fibres (Fig. 6C). Whereas B-ZnONC-treated cells displayed fragmented and diffuse/agglutinated F-actin, with loss of stress fibre integrity and reduced F-actin assembly. Interestingly, the treated cells exhibited a loss of cellular structural tension, with their shapes becoming rounded and cell-cell connections were partially detaching (Fig. 6C). Furthermore, we performed the DAPI/PI assay in which A549 cells were exposed to 25 ppm B-ZnONCs. The PI-stained cells are significantly higher in the treated condition, whereas in control cells, very few cells have taken up PI dye within the nucleus (Fig. 6D). Overall, these findings indicate that the B-ZnONCs exert their biological activity by targeting membrane lipid organization, thereby triggering cytoskeletal remodelling characterised by F-actin disassembly, subsequently membrane remodelling and perturbation. Moreover, the rise in PI uptake and the FE-SEM-visualised membrane surface disruption were consistent with the atomistic membrane disordering predicted by our MACE-LoRA potential (Section 3.4), in which persistent Zn–phosphate coordination drives local expansion in area per lipid and measurable acyl-chain fluidisation at the nanoclusters contact footprint.

**Figure 6.**
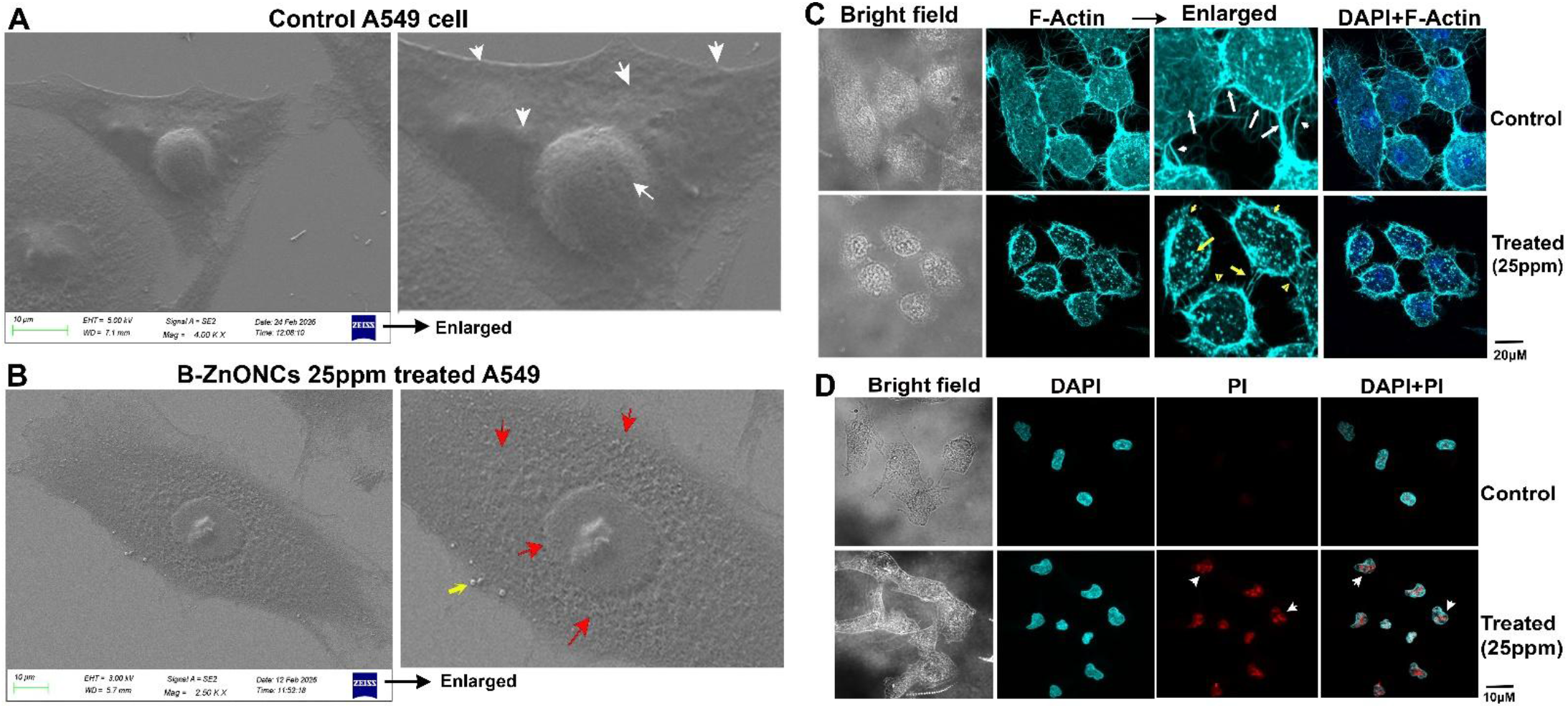
Membrane integrity and cytoskeletal disruption by the effects of B-ZnONCs. (A) Representative scanning electron microscopy (SEM) images of control A549 cells showing normal cellular morphology with an intact plasma membrane, smooth cell surface, and well-defined membrane protrusions (white arrows). Enlarged images highlight the preserved cellular architecture. However, (B) SEM images of A549 cells treated with 25 ppm B-ZnONCs attachment (yellow arrow), demonstrate markedly morphological disruption, cell shrinkage, porous membrane, and loss of membrane integrity (red arrows). (C) Imaging of the F-actin cytoskeleton by phalloidin (cyan) in A549 cells and nuclear staining with DAPI (blue). Untreated cells display well-organized actin filaments, intact cytoskeletal architecture and cell-cell adhesion (white arrows). Treatment with 25 ppm B-ZnONCs results in marked disruption of cortical F-actin organisation, loss of stress fibres, impaired cell-cell junctions, and cytoskeletal disassembly (yellow arrows), consistent with impaired cellular integrity and cellular rounding. Scale bar = 20 μm. (D) Fluorescence microscopy of A549 cells stained with DAPI (blue) and propidium iodide (PI) (red) following treatment with 25 ppm B-ZnONCs. Control cells exhibit intact nuclei with minimal PI staining, whereas treated cells show increased PI-positive nuclei, indicating compromised membrane integrity. Scale bar = 10 μm.

Overall, these phenotypic and mechanistic datasets established that the broad-spectrum bactericidal and anti-cancer activities of the B-ZnONCs were fundamentally triggered by site-specific Lewis acid-base coordination at the nanoparticle-biomembrane interface.

### 3.6 B-ZnONCs induced Intracellular ROS Accumulation and G2/M phase cell cycle arrest in A549 cells

Given that membrane damage often precedes or accompanies oxidative stress, we quantified intracellular reactive oxygen species (ROS) levels using the DCFH-DA fluorescent probe in A549 cells with or without B-ZnONCs treatment. Exposure to B-ZnONCs at 15 and 25 ppm for 24 and 48 h resulted in concentration-dependent significant increases in ROS (Fig 7A). After 48 h, with mean fluorescence intensities approximately 1.5- and 3-fold higher in 15 and 25 ppm B-ZnONCs-treated cells than those of untreated control cells, respectively. Further analysis revealed that time-dependent accumulation of ROS, with maximal levels detected at 48 h post-exposure (Fig. 7A-B). These data indicate that oxidative stress is an early mediator of B-ZnONC-induced cytotoxicity. To determine whether the observed growth inhibition arises from cell-cycle perturbation, PI-based flow cytometry was performed. Treatment with B-ZnONCs (25 ppm) induced a significant accumulation of A549 cells in the G2/M phase, rising from 23.94% (control) to 36.6% at 24 h and further to 40.19% at 48 h. Concurrently, the sub-G0 population-a marker of apoptotic fragmentation-also increased from 2.94% in controls to 8.94% at 48 h, indicating that prolonged G2/M arrest eventually leads to cell death. Colchicine, a known G2/M checkpoint activator, was used as a positive control to validate the assay conditions (Fig. 7C-D). Next, western blotting revealed dynamic regulation of cell cycle proteins. cyclin B1, a requisite cyclin for mitotic entry, was significantly overexpressed after 48 h in a dose-dependent manner in treated cells, but not in control cells, consistent with G2-phase accumulation. Critically, the tumour suppressor p53 and its downstream cyclin-dependent kinase inhibitor p21 expression were both significantly upregulated after 48 h in B-ZnONCs-treated cells as compared to control A549 cells (Fig. 7E-F). This activation of the p53/p21 axis provides a molecular rationale for the observed connection of the G2/M checkpoint and subsequent growth arrest, followed by cell death.

**Figure 7.**
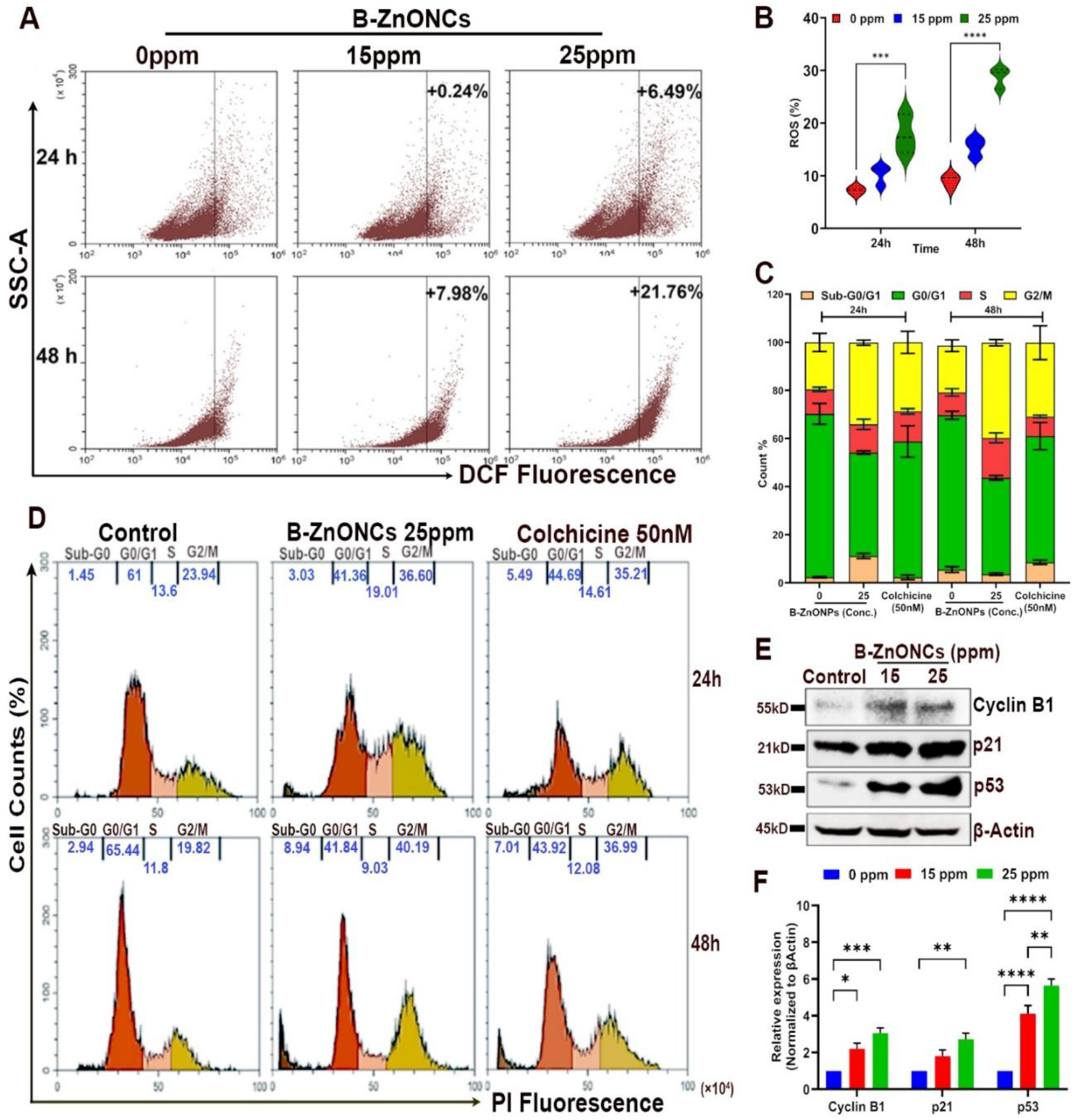
B-ZnONCs induce oxidative stress and cell cycle arrest in A549 lung cancer cells. (A) Representative flow cytometric dot plots showing intracellular ROS production in A549 cells following treatment with 0, 15, and 25 ppm B-ZnONCs for 24 and 48 h using the DCFH-DA assay. B-ZnONCs treatment resulted in a concentration- and time-dependent increase in DCF fluorescence, indicating elevated ROS generation. (B) Quantitative analysis shows a significant increase in ROS production at 15 and 25 ppm, with the highest ROS levels observed after 48 h of treatment. Statistical significance is indicated as ***p < 0.001 and ****p < 0.0001. (C-D) Representative stacked bar graph of 3 independent experiments and flow cytometric DNA content histograms of A549 cells stained with or without PI treatment with 25 ppm B-ZnONCs for 24 and 48 h, respectively. Cells treated with colchicine (50 nM) served as a positive control for G₂/M arrest. Histograms illustrate the distribution of cells in the Sub-G0/G1, G0/G1, S, and G₂/M phases of the cell cycle. The percentage of cells in each phase is written in blue colour. Data indicate concentration- and time-dependent induction of G₂/M arrest accompanied by an increase in the apoptotic Sub-G0/G1 population, suggesting enhanced cell death. (E-F) Representative Western blot analysis of cell cycle regulatory proteins in A549 cells treated with 15, and 25 ppm B-ZnONCs. Protein expression of Cyclin B1, p21, and p53 was evaluated, with β-actin used as the loading control. Densitometric analysis by Image J software of Western blot bands normalized to β-actin. Relative protein expression analysis shows downregulation of Cyclin B1 and upregulation of p21 and p53 in B-ZnONC-treated cells compared with the untreated control. Statistical significance is represented as p< 0.05 (*), p< 0.01 (**), p< 0.001 (***), and p< 0.0001 (****). Data are presented as mean ± SE from at least 3 independent experiments.

### 3.7 B-ZnONCs trigger mitochondrial membrane depolarisation and induce intrinsic apoptosis

Given the significant upregulation of the p53/p21 axis in B-ZnONCs-treated A549 cells, we assessed the intrinsic apoptotic pathway with mitochondrial membrane dysfunction, a hallmark of this pathway. First, we checked mitochondrial ROS (mito-ROS) with MitoSOX Green. There was a significant increase in fluorescence in A549 cells upon 24 h treatment with B-ZnONCs (Fig. 8A and Fig. S9). The results showed that B-ZnONCs induced significant mito-ROS generation, corroborating our previous findings on overall ROS generation. Generation of mito-ROS may induce mitochondrial dysregulation. Next, we used rhodamine 123 staining and flow cytometry to assess mitochondrial membrane potential (ΔΨm). The accompanying decrease in mean fluorescence intensity confirmed global mitochondrial depolarization (Fig 8B). B-ZnONC-treated cells exhibited a significant increase in the population with reduced rhodamine 123 fluorescence, indicative of ΔΨm dissipation. The 25 ppm B-ZnONCs-treated cells showed ∼42% increase in ΔΨm after 48 h of treatment as compared to control A549 cells (Fig. 8B and Fig. S10).

**Figure 8.**
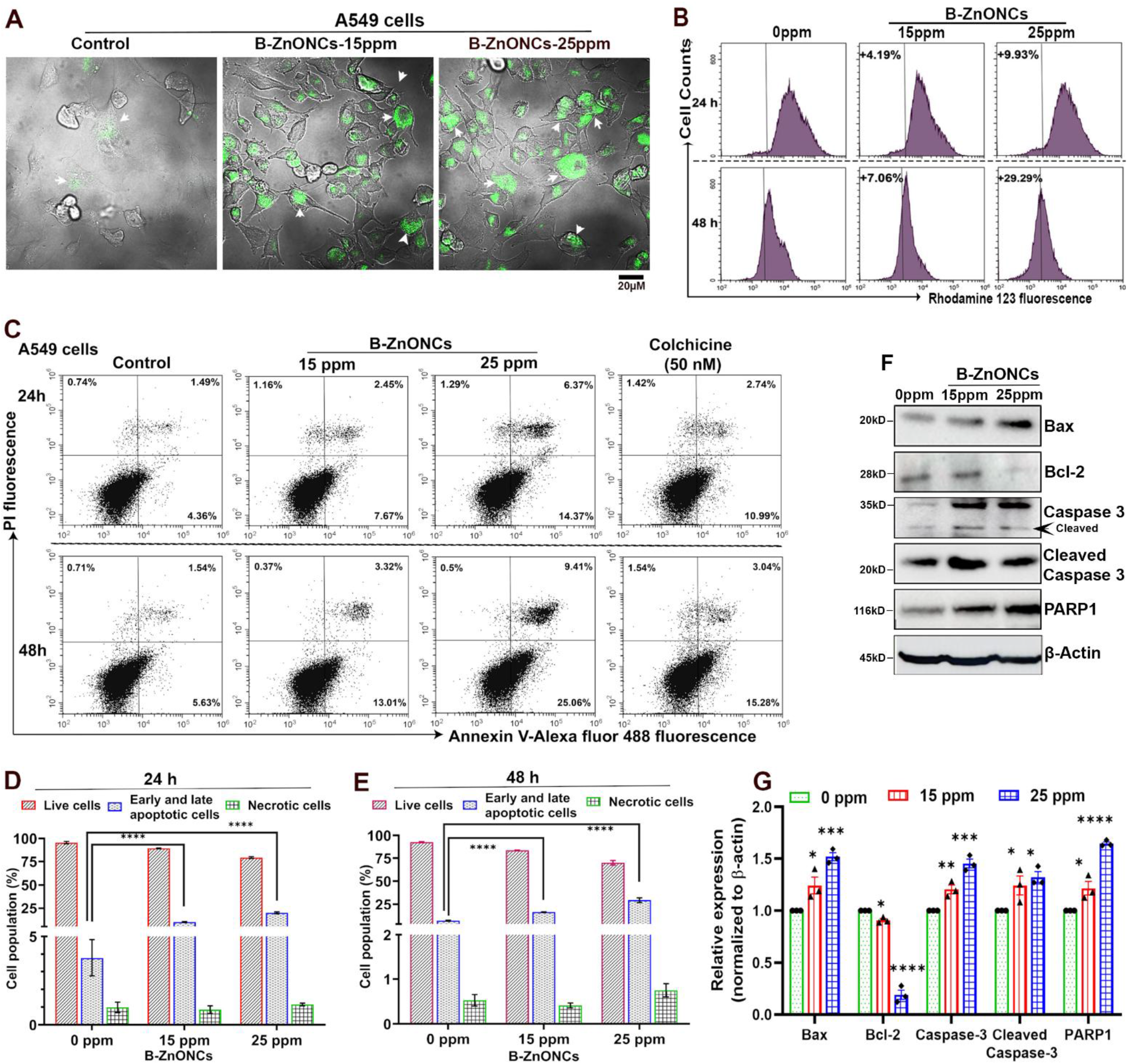
B-ZnONCs induce mitochondrial dysfunction and mitochondria-mediated apoptosis in A549 cells. (A) Representative fluorescence microscopy images showing changes in mitochondrial ROS and membrane potential in A549 cells following exposure to B-ZnONCs (15, 25 ppm). Green fluorescence indicates mitochondrial ROS staining. White arrowheads denote cells exhibiting mitochondrial disruption and elevated mito-ROS. Scale bar = 20 μm. (B) Flow cytometric analysis of mitochondrial membrane potential (ΔΨm) using Rhodamine 123 staining after 24 and 48 h of exposure to B-ZnONCs (0, 15, and 25 ppm). Histograms demonstrate a concentration- and time-dependent loss of mitochondrial membrane potential, as shown in increased percentage than control cells. (C-E) Annexin V-FITC/PI flow cytometric analysis of apoptosis in A549 cells after 24 and 48 h of treatment with B-ZnONCs (0, 15, and 25 ppm). Colchicine (50 nM) was used as the positive control. Representative dot plots illustrate the quantitative distributions of viable, early-apoptotic, late-apoptotic, and necrotic cell populations. Data are expressed as mean ± SE from three independent experiments (n = 3). Statistical significance was determined using one-way ANOVA with p< 0.05 (*), p< 0.01 (**), p< 0.001 (***), and p< 0.0001 (****), compared with the untreated control unless otherwise indicated. (F-G) Relative protein expression levels of apoptotic markers (Bax, Bcl-2, Caspase-3, Cleaved Caspase-3, and PARP1) normalized to β-actin, as determined by densitometric analysis of Western blots and corresponding representative images.

A significant increase in sub-G0 population at 48 h (Fig 7C-D) indicated the death of cells by B-ZnONCs in A549 cells. To investigate, apoptosis was quantified using Annexin V-FITC/propidium iodide dual staining. Treatment with 15 and 25 ppm B-ZnONCs for 24 and 48 h resulted in a substantial increase in apoptosis in A549 cells. Colchicine at 50 nM was used as a positive control in this experiment. Notably, flow cytometric analysis revealed a marked increase in the apoptotic cell population in the treated samples after 48 h (Fig. 8C). A549 cells treated with 25 ppm of B-ZnONCs for 48 h showed 25.06% early apoptotic cells, and 9.41% late apoptotic cells, respectively, compared to only 5.63% early apoptotic cells, and 1.54% late apoptotic cells were observed in untreated control cells (Fig. 8D-E). The significant rise in the apoptotic cell population in a dose- and time-dependent manner prompted assessment of apoptotic markers in B-ZnONC-treated cells. The apoptotic response was time-dependent, with a pronounced effect at 48 h than at 24 h. Molecular validation of intrinsic pathway activation revealed a clear shift in the Bcl-2 family rheostat. The expression of pro-apoptotic Bax was significantly upregulated, whereas anti-apoptotic Bcl-2 was downregulated, leading to an elevated Bax/Bcl-2 ratio in the B-ZnONCs-treated cells as compared to the control. Furthermore, we observed increased expression and proteolytic cleavage of executioner caspase-3, along with cleavage of its substrate, poly(ADP-ribose) polymerase-1 (PARP1), providing unambiguous biochemical evidence of terminal apoptotic execution (Fig. F-G). Collectively, these findings establish that B-ZnONCs induce apoptosis exclusively via the mitochondria-dependent intrinsic cascade.

### 3.8 B-ZnONCs Impair ATP Production and Cellular Respiration in A549 Cells

Finally, we wanted to check whether the respiration rate of the treated cells was depleted overall due to the effect of B-ZnONCs. We used Seahorse XF Real-Time ATP Rate Assay Kit to assess the effect of B-ZnONCs in A549 cells with or without treatment. Before the first injection (Oligo), all control and treated samples showed basal oxygen consumption rate (OCR), representing mitochondrial respiration via oxidative phosphorylation. After oligo injection, complex V of the electron transport chain is blocked, resulting in decreased OCR, with the remaining OCR constituting proton leakage and non-ATP respiration. Upon the second injection (ROT/AA), OCR falls again, and only non-mitochondrial (glycolytic ATP) oxygen consumption remains active. Here, as expected, the control A549 cells showed significantly higher ATP production rates (basal OCR and basal extracellular acidification rate [ECAR]) than the treatment groups (15 and 25 ppm of B-ZnONCs). Moreover, the glycolytic ATP production rate is higher in control cells than in treated cells after adding ROT/AA, indicating complete metabolic stress induced by B-ZnONCs (Fig. 9A-B). ECAR represents all extracellular acidification in the medium, mainly from lactate produced by glycolysis. Upon Oligo injection, the samples shift from mitochondrial to glycolytic ATP production; however, at 15 ppm and 25 ppm B-ZnONCs treatments, there was a drastic decrease in ECAR, indicating that cells are unable to generate glycolytic ATP as well. Even with an ROT/AA injection, there was no significant increase in ECAR rate in the treatment group compared to the control cells. These results indicate that the 15 and 25 ppm B-ZnONC treatments, respectively, impaired mitochondrial ATP production and negated the ability of the cells to compensate through glycolytic ATP (Fig 9A-B and Fig S11). These findings were corroborated by previous results: the OCR/ECAR ratio showed that the majority of control A549 cells were in an energetic state with high glycolytic and mitochondrial respiration, whereas B-ZnONCs-treated cells showed complete metabolic stress caused by mitochondrial dysfunction, as previously demonstrated with profoundly low mitochondrial and glycolytic respiration (Fig. 9C). Upon treatment of A549 cells with B-ZnONCs (15 and 25 ppm), both mitochondrial ATP as well as Glycolytic ATP generation were significantly affected and resulted in a drastic decrease in overall ATP production (Fig. 9D-F and Fig. S12). Moreover, the proton efflux rate (PER) correlated with proton generation only during the glycolysis-mediated acidification of pyruvate, unlike ECAR. A decrease in PER, even after ROT/AA, indicated that cells exhibited highly impaired metabolic behaviour in response to B-ZnONC treatment and were unable to compensate for glycolytic ATP production compared to control cells (Fig. 9G and Fig. S13). Collectively, Seahorse profiles of A549 cells treated with B-ZnONCs showed significantly reduced OCR and ECAR, strongly supporting the induction of bioenergetic collapse. B-ZnONP impairs mitochondrial and glycolytic respiration, leading to overall ATP depletion and activation of mitochondrial apoptotic signalling. This metabolic failure can contribute to cell cycle arrest and culminate in caspase-dependent apoptosis. Overall, using these data, including those from previous sections, we can infer that B-ZnONCs can induce anti-membrane-driven cytoskeletal dysfunction, which is an early cellular event that may contribute to ROS-driven mitochondrial dysfunction, loss of cellular homeostasis, metabolic suppression, and cellular death.

**Figure 9.**
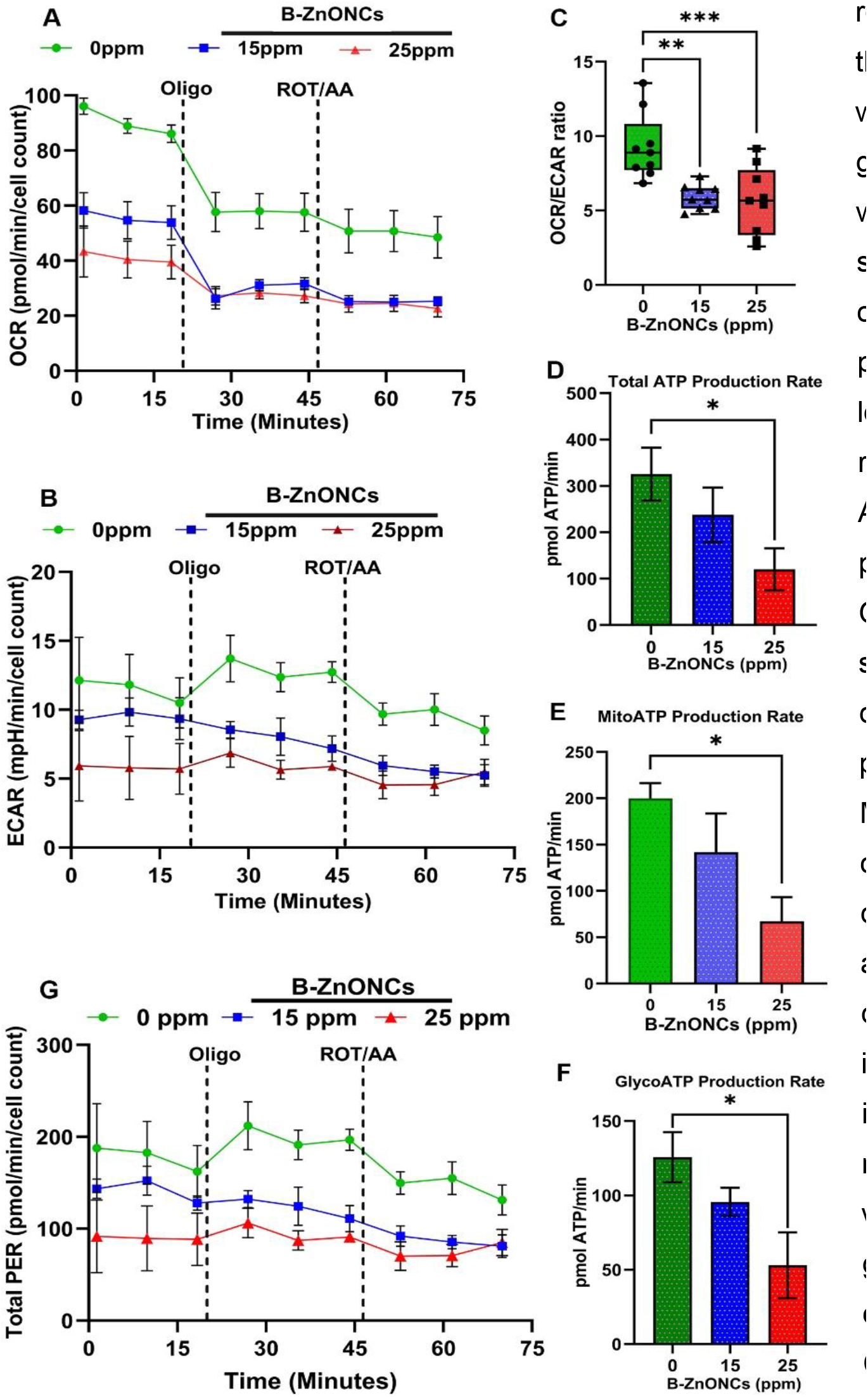
B-ZnONCs impair mitochondrial bioenergetics and ATP production in A549 cells. (A-B) Seahorse XF Cell Mito Stress Test showing the oxygen consumption rate (OCR) of A549 cells treated with or without B-ZnONCs. Oligomycin (Oligo) and rotenone/antimycin A (ROT/AA) were sequentially injected at an indicative time interval to assess mitochondrial respiratory function. B-ZnONCs markedly reduced basal and maximal mitochondrial respiration in a concentration-dependent manner (15 and 25 ppm). Extracellular acidification rate (ECAR) measured during the Seahorse XF Cell Mito Stress Test. B-ZnONC treatment altered glycolytic activity, indicating metabolic reprogramming associated with mitochondrial dysbiogenesis. (C) Quantification of the OCR/ECAR ratio shows a significant down-shift in cellular energy metabolism after B-ZnONC treatment. (D) Total ATP generation declined markedly as B-ZnONC concentration increased, confirming severe impairment of cellular bioenergetics. (E) Mitochondrial ATP production rate (MitoATP) was measured, showing B-ZnONCs significantly decreased mitochondrial ATP generation in a concentration-dependent manner. (F) Glycolytic ATP production rate (GlycoATP) following exposure to B-ZnONCs. Glycolytic ATP production was significantly reduced, particularly in cells treated with 25 ppm B-ZnONCs and (G) Total proton efflux rate (PER) of A549 cells treated with or without B-ZnONCs. PER analysis demonstrates an overall reduction in cellular metabolic activity following nanoparticle exposure, with a significant decrease observed in cells treated with 25 ppm. All data are presented as mean ± SE from three independent experiments (n = 3). Statistical analysis was performed using one-way ANOVA followed by a multiple comparison test. Statistical significance is indicated as ANOVA with p< 0.05 (*), p< 0.01 (**), and p< 0.001 (***), compared with the untreated control (0 ppm), unless otherwise indicated.

## Discussion

The phytochemical-associated surface chemistry of the B-ZnONCs may be an important determinant of their interaction with biological interfaces. Persistent hydroxyl, carbonyl, and phenolic FTIR signatures after calcination are consistent with *C. thevetia* petal extract contributing to nanoparticle formation and surface capping, in line with the dispersion and morphological behaviour reported for other plant extract-mediated ZnO preparations [75–77]. The flower-like nanosheet morphology likewise fits the pattern of phytochemical-directed anisotropic growth documented across green ZnO syntheses [72,78]. Such surface functionalization is known to influence nanoparticle stability and biological activity, yet how phytochemical-associated surface chemistry contributes to molecular recognition at membrane interfaces remains poorly defined. The chemically heterogeneous surface generated during biogenic synthesis may therefore influence the accessibility and reactivity of surface-Zn centres at the membrane interface.

The antibacterial activity of the B-ZnONCs was accompanied by pronounced membrane-associated effects. Both *S. aureus* and *E. coli* were susceptible to the nanoparticles, although *S. aureus* exhibited greater sensitivity. This difference is consistent with reports of greater antibacterial activity of green-synthesised ZnO preparations against *S. aureus* [79] and with the additional permeability barrier associated with the Gram-negative outer membrane [1,74]. FE-SEM revealed nanoparticle-associated surface roughening, deformation, shrinkage, and partial collapse, accompanied by increased PI uptake, indicating substantial alterations in membrane integrity. These findings identify membrane disruption as a prominent early cellular response to exposure to B-ZnONCs and provide an experimental basis for examining the molecular interactions that accompany nanoparticle attachment. A related pattern of biological activity was observed in A549 cells as well. Remarkably, B-ZnONCs exhibited cytotoxic effects in both cancerous (A549 and HCT116) and normal bronchial epithelial (BEAS-2B) cells, although BEAS-2B and A549 cells appeared to have somewhat similar susceptibility, and the difference in cytotoxicity between cancerous (A549 and HCT116) and normal cells was relatively modest, indicating limited cancer-cell selectivity. This observation was important from a therapeutic perspective and prompted proceeding with more B-ZnONC-susceptible A549 cells rather than HCT116 cells. Nevertheless, similar consequences apply to conventional chemotherapeutic agents such as cisplatin and paclitaxel, which, despite substantial clinical efficacy, can also affect normal proliferating cells, thereby producing dose-limiting toxicities [80]. B-ZnONC exposure to A549 cells produced a progressive loss of cell viability, along with marked suppression of clonogenic growth, migration, and 3D-spheroid formation. Such responses are consistent with the reported anticancer activity of plant-mediated ZnO nanomaterials and related biogenic preparations [81–84]. The strong reduction in clonogenic capacity indicates that the effects of B-ZnONCs persist beyond the initial loss of metabolic viability, while the reduction in spheroid number and size is consistent with impaired long-term tumour-cell propagation. The concordance among membrane-associated morphological changes, PI uptake, loss of cellular architecture, and inhibition of these long-term phenotypes suggests that membrane perturbation is an important physical component of the biological response to B-ZnONCs.

Membrane association produced localized changes in lipid organization, with the reduction in POPG sn1 |S_CD| most pronounced in the headgroup-proximal region, whereas changes in the sn2 chain were comparatively smaller. The modest changes in global membrane thickness and area per lipid contrasted with the more pronounced increase in local area per lipid around the nanoparticle contact region, indicating that membrane reorganization was spatially concentrated at the nanoparticle-membrane interface rather than uniformly distributed across the bilayer. Similar localized perturbations have been reported for nanoparticles interacting with phospholipid membranes [81,85]. The membrane-bound Zn[7] configuration includes recruitment of two phosphate oxygen atoms, yielding a six-coordinate environment that provides a structural basis for a possible Lewis acid–base contribution to Zn-phosphate recognition. Experimental studies of Zn²⁺-phospholipid interactions similarly indicate that Zn association with phosphate groups involves both electrostatic and more specific coordination-type contributions [15]. In the present system, the localized Zn–phosphate geometry is therefore compatible with a site-specific coordination contribution operating within the broader electrostatic environment of the charged interface. Notably, the simulated Zn₁₂O₁₂(OH)₄HCOO⁻ nanocluster carries a net charge of −1, and the experimentally synthesized B-ZnONCs exhibit a negative zeta potential (−27.63 ± 1.13 mV), as do *S. aureus* cells (≈ −35.6 mV [86]); consequently, adsorption onto the net-anionic membrane is not readily explained by whole-particle electrostatic attraction alone. A single-point MACE-LoRA calculation for the representative membrane-bound configuration yielded ΔE_int = −112.6 kJ mol⁻¹, indicating favourable interaction within the selected subsystem. Because this energy was obtained for a single unsolvated, unrelaxed subsystem, it does not provide a decomposition of coordination and electrostatic contributions. Thus, the combined structural and energetic evidence supports the Zn-phosphate geometry as a candidate Lewis acid–base interaction motif, rather than establishing a definitive coordination bond.

The membrane-associated effects provide a plausible physical connection to the experimentally observed cellular phenotypes. Plasma membrane organization and mechanical tension are closely coupled to cortical actin architecture, while membrane-associated signalling complexes regulate actin dynamics and cellular morphology [87,88]. Perturbation of the lipid environment can therefore propagate into the cortical cytoskeleton, affecting stress-fibre organization, cell shape and mechanical stability. Consistent with this relationship, B-ZnONC exposure produced extensive F-actin fragmentation, loss of stress fibres and cellular rounding [24]. These structural changes provide a plausible basis for the pronounced inhibition of migration and long-term proliferative capacity observed in the A549 experiments. The relevance of membrane lipid composition is further supported by the role of anionic phospholipids in determining cellular interactions with membrane-active metal-containing molecules [89].

The downstream cellular response extended from membrane and cytoskeletal perturbation to oxidative and mitochondrial stress. ROS generation is a well-established component of the biological activity of ZnO nanomaterials [90]. In the present system, increased mitochondrial ROS, loss of mitochondrial membrane potential, activation of the p53/p21 axis and G2/M cell-cycle arrest were accompanied by an increasing sub-G0 population, indicating progressive engagement of stress-responsive and apoptotic pathways. The subsequent increase in the Bax/Bcl-2 ratio together with caspase-3 activation and PARP cleavage is consistent with activation of the intrinsic mitochondrial apoptotic pathway [25,26]. Rather than representing isolated cellular endpoints, these responses can be viewed in the context of the membrane-associated perturbation described above, with membrane and cytoskeletal stress providing a plausible context for the subsequent mitochondrial response. The bioenergetic measurements further reveal the functional consequence of this cellular stress. B-ZnONC treatment simultaneously reduced oxidative phosphorylation and glycolytic activity, thereby suppressing ATP production from both mitochondrial and glycolytic pathways. This dual impairment is particularly relevant to tumour-cell biology because metabolic plasticity can allow cancer cells to compensate for inhibition of a single energy-producing pathway [27]. Simultaneous suppression of respiratory and glycolytic ATP generation is therefore consistent with reduced compensatory capacity and provides a plausible explanation for the sustained loss of clonogenic potential and progression toward apoptotic cell death. The bioenergetic phenotype consequently extends the membrane-associated mechanism into a systems-level loss of cellular energy homeostasis.

Taken altogether, the findings support a membrane-centred molecular-to-cellular framework in which the chemically heterogeneous, phytochemical-functionalized surface of B-ZnONCs interacts with anionic membrane phospholipids, accompanied by localized membrane reorganization and downstream cellular stress involving the cytoskeleton, mitochondria and cellular energy metabolism across bacterial and A549 systems. The membrane-bound Zn[7] configuration provides structural evidence for a possible Zn-phosphate coordination contribution, while the negative overall charge of the nanocluster and the experimental negative zeta potential argue against a simple whole-particle electrostatic explanation. The resulting mechanism therefore represents a testable model in which local Zn-phosphate interactions operate within the broader electrostatic environment of the nanoparticle-membrane interface, rather than an established coordination mechanism.

## Conclusion

This study establishes a multiscale framework linking the phytochemical-functionalized surface of B-ZnONCs to membrane interactions and downstream cellular dysfunction. Atomistic simulations revealed a persistent association of the ZnONC with anionic phospholipid membranes, accompanied by localized lipid reorganization and recruitment of phosphate oxygen atoms by a surface Zn centre. The resulting six-coordinate Zn[7] environment provides a structural basis for a possible Lewis acid-base contribution to Zn–phosphate recognition. Importantly, the overall negative charge of the simulated nanocluster and the experimentally measured negative zeta potential indicate that membrane adsorption cannot be explained solely by whole-particle electrostatic attraction, supporting a model in which local Zn–phosphate interactions operate within the broader electrostatic environment of the interface. MACE-LoRA analysis further resolved the local interfacial configuration and yielded a favourable interaction energy for the representative Zn-phosphate-associated state, although this calculation does not, by itself, distinguish coordination-specific from electrostatic contributions. The membrane-associated molecular changes were accompanied by bacterial membrane disruption and A549 cellular responses involving cytoskeletal disorganization, mitochondrial stress, apoptosis and simultaneous impairment of oxidative and glycolytic energy metabolism. Together, these findings support a membrane-centred mechanistic model in which the chemically heterogeneous surface of B-ZnONCs is coupled to localized membrane reorganization and subsequent cellular stress across bacterial and mammalian systems. Within this framework, the Zn-phosphate geometry represents a candidate Lewis acid-base interaction motif rather than an established coordination mechanism, providing a testable molecular hypothesis for future spectroscopic and comparative membrane studies.

## Funding and Acknowledgement

SP is supported by the IISER Tirupati seed grant IISER-T/NFSG/SP/2024; SP is also partly supported by the grant BITSTP/2026/017. The authors would like to acknowledge IISER Tirupati and the CGCRI Kolkata for their instrumentation facilities and for providing support in performing experiments.

## Conflict of Interest

The authors disclose no conflict of interest

## Author’s contributions

***Elita Chatterjee***- Investigation, synthesis of nanoparticles, MD simulation; ***Sarvesh K. Mishra***-Investigation, methodology, data curation; ***Aryan Kumar***- Investigation, data curation, data analysis; ***Subhashree P. Panda***- Investigation, data analysis; ***Satyabrata Bhattacharya***-Investigation; ***Pratyasha Rudra***- Investigation; ***Tumpa Mahato***- Data curation; ***Jayanta Mandal***- Data curation, formal analysis; ***Swastik Mondal***- Methodology, formal analysis, resources; ***Sandip Mukherjee***- Formal analysis, review; ***Sangram Sinha***- Conceptualization, Supervision, methodology, software, quantum mechanical calculations, MD simulations, formal analysis, writing-original draft, review; ***Santanu Paul***- Conceptualization, supervision, methodology, data analysis, figures making, writing-original draft, review

## Data Availability

The data and raw files of this study are available from the corresponding authors upon request. All data generated or analyzed during this study are included in the published article and its supplementary files.

## Declaration of AI-Assisted Technologies

During the preparation of this manuscript, the authors used Grammarly solely to improve the grammar and overall presentation. AI tools were not used to generate, analyze, interpret, or fabricate experimental data, results, figures, or scientific conclusions. All results, methodology, and interpretations were thoroughly evaluated and verified by the authors, who take full responsibility for the originality of the work.

## Supplementary Files

### Supplementary Figures

**Figure S1.**
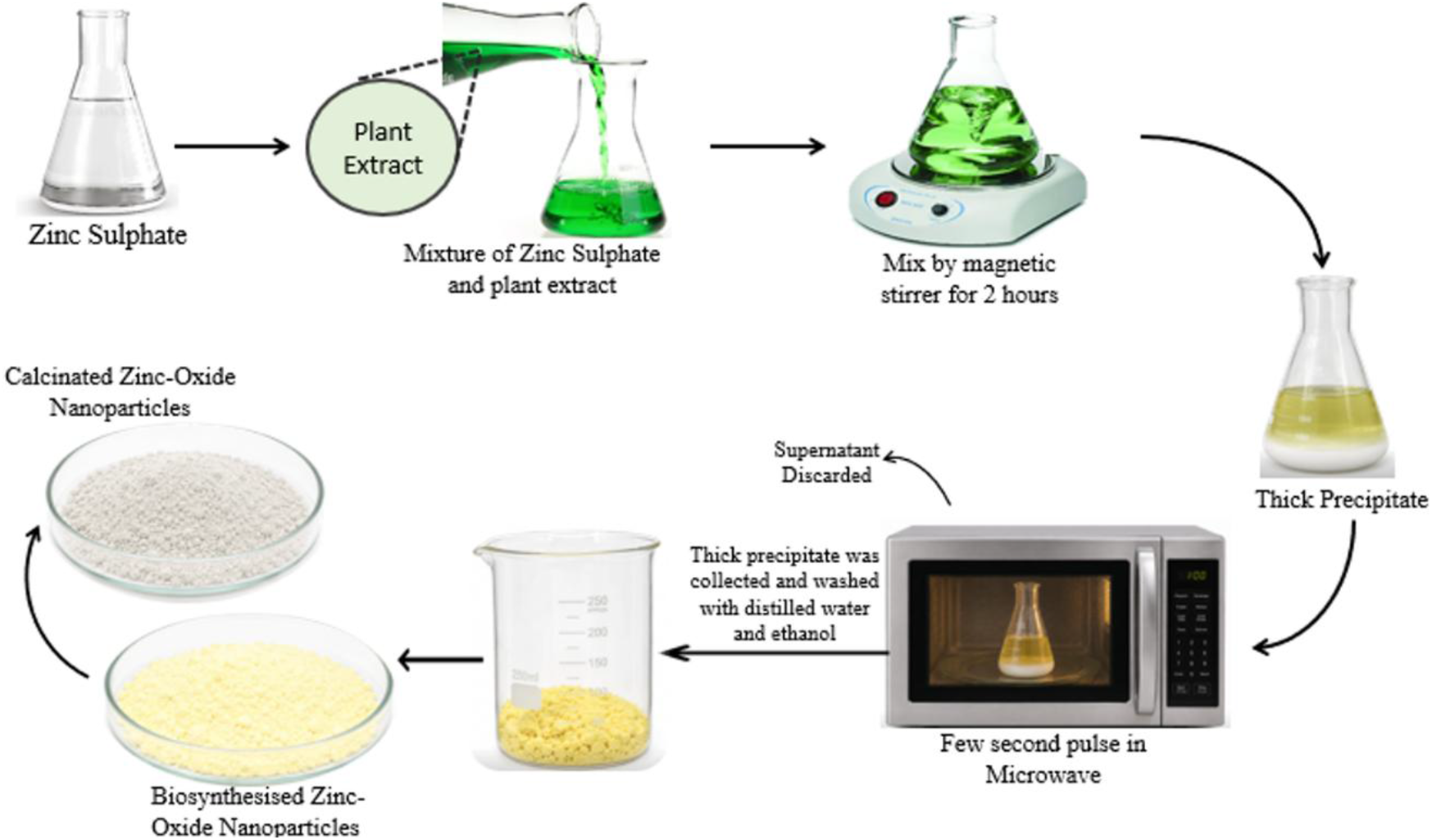
Schematic representation of the green synthesis of biogenic ZnO nanoclusters using the aqueous petal extract of *Cascabela thevetia* (L.) Lippold.

**Figure S2.**
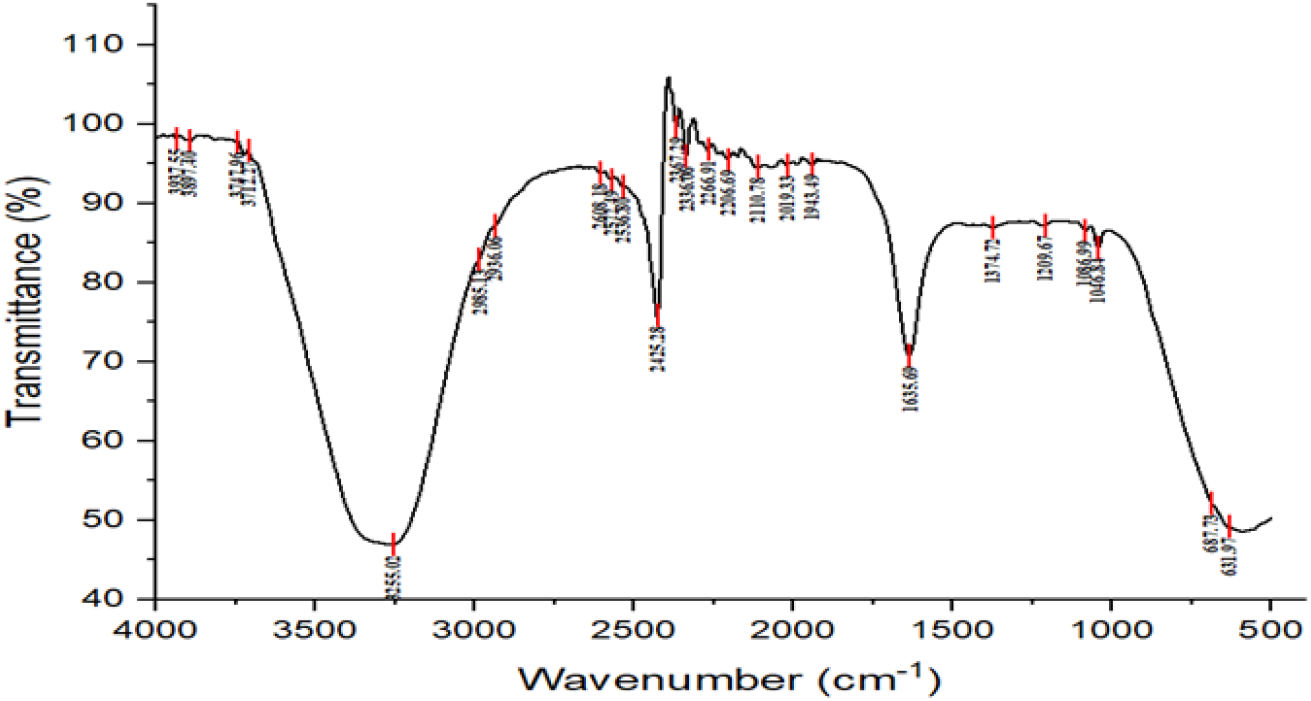
FT-IR spectrum of the aqueous petal extract of *C. thevetia*, showing characteristic phytochemical functional-group absorptions

**Figure S3.**
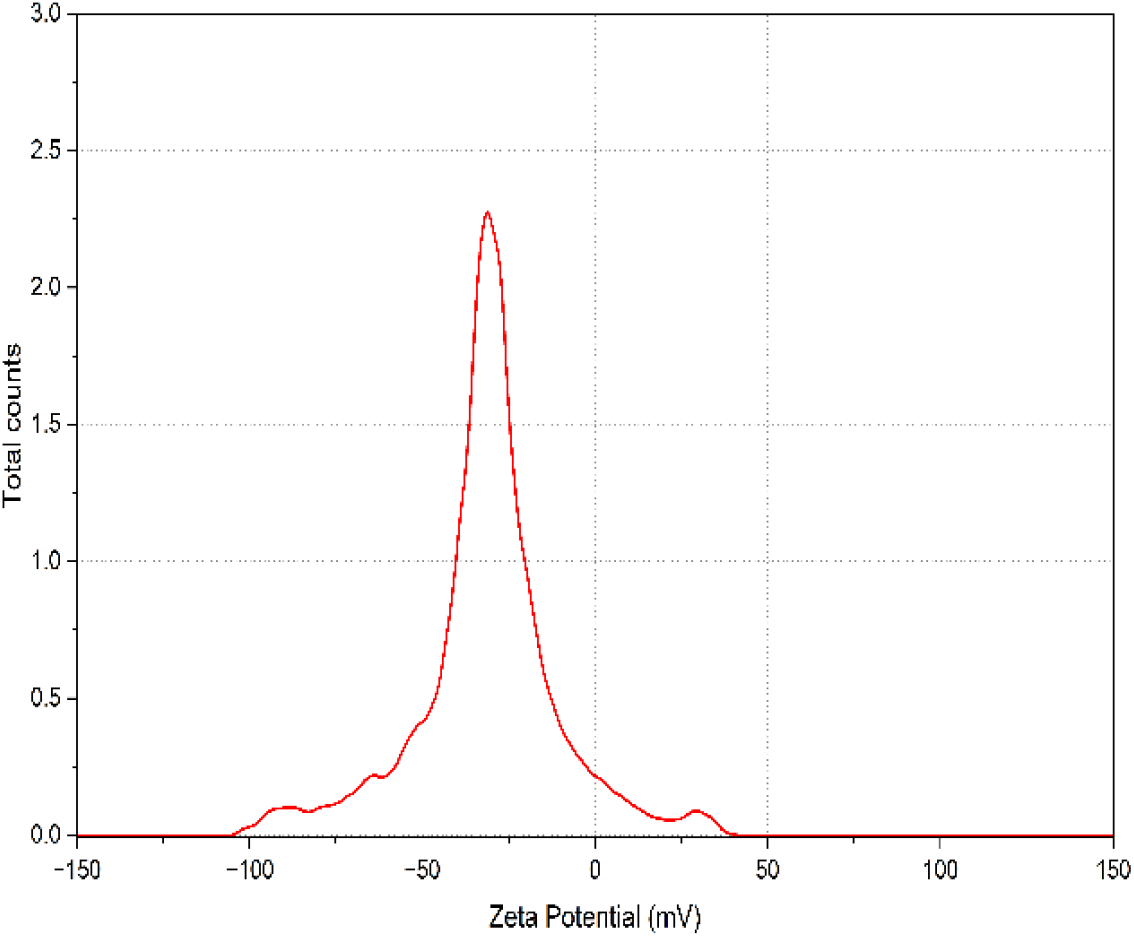
ζ-potential distribution of biogenic ZnO nanoclusters (mean −27.63 ± 1.13 mV).

**Figure S4:**
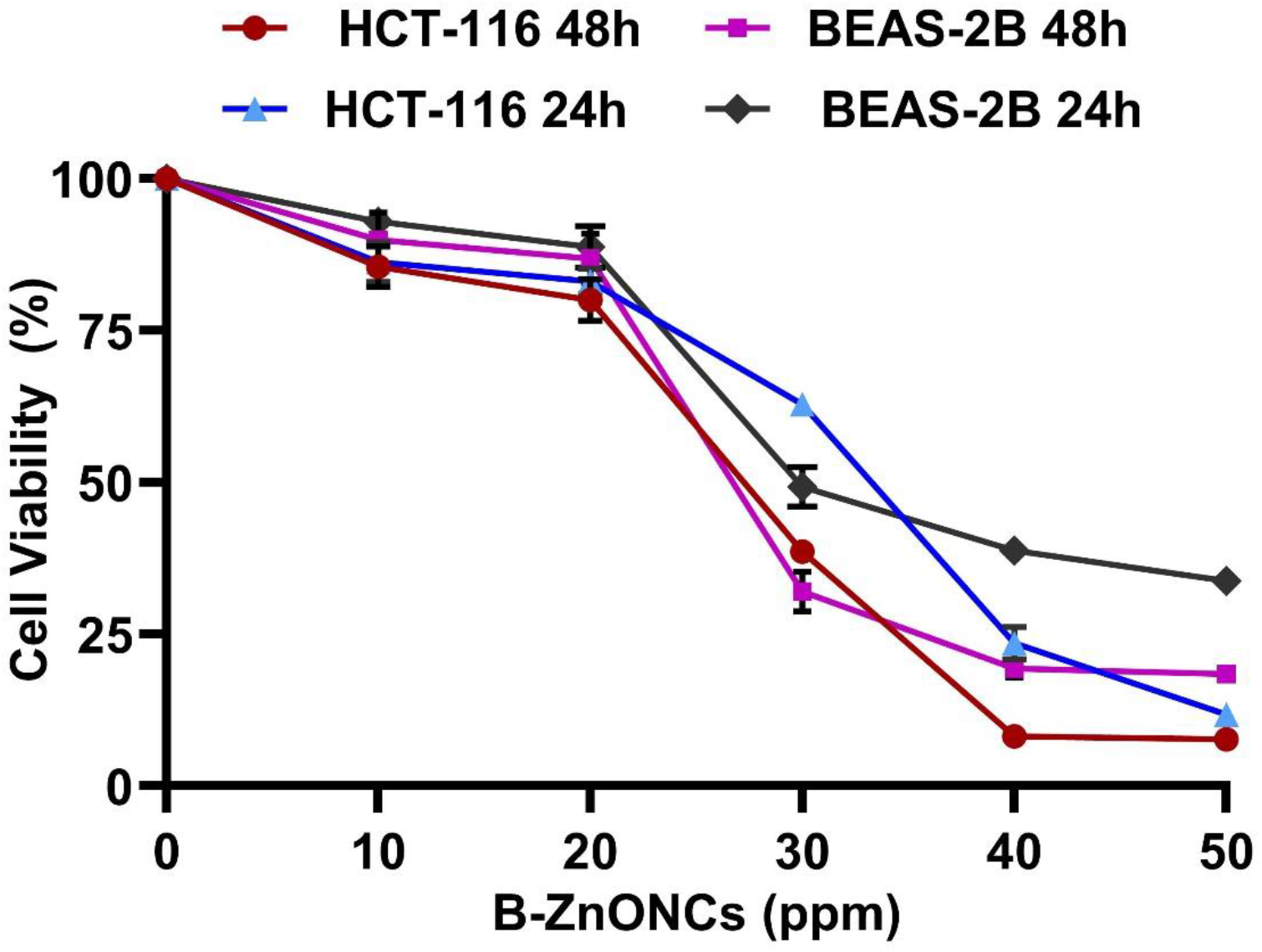
Cell viability assay by B-ZnONCs (0–50 ppm) for 24 and 48 h by MTT assay. The antiproliferative activity of B-ZnONCs was quantitatively assessed in HCT-116 (colon cancer cells) and BEAS-2B (Normal lung bronchial epithelial cells) using the MTT assay in a time-dependent manner.

**Figure S5.**
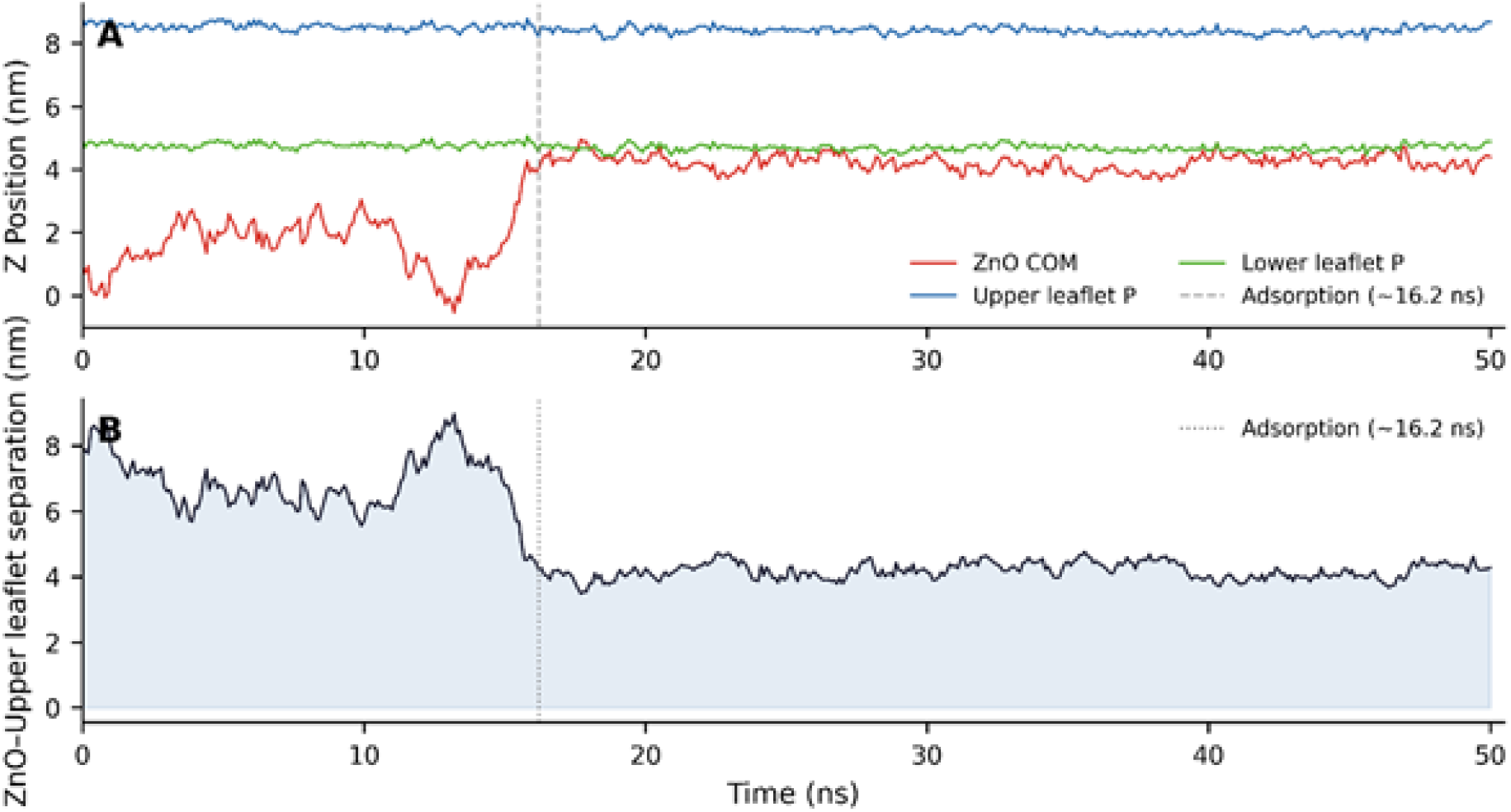
Time-resolved membrane approach of the ZnO nanocluster during molecular dynamics simulations. (A) Z-coordinate trajectories of the ZnO nanocluster center of mass (COM), together with the phosphorus atoms of the upper and lower membrane leaflets, showing rapid membrane approach followed by stable adsorption at approximately 16.2 ns (grey dashed line). (B) Separation between the ZnO nanocluster COM and the upper membrane leaflet as a function of time, demonstrating persistent membrane association after adsorption without spontaneous desorption.

**Figure S6.**
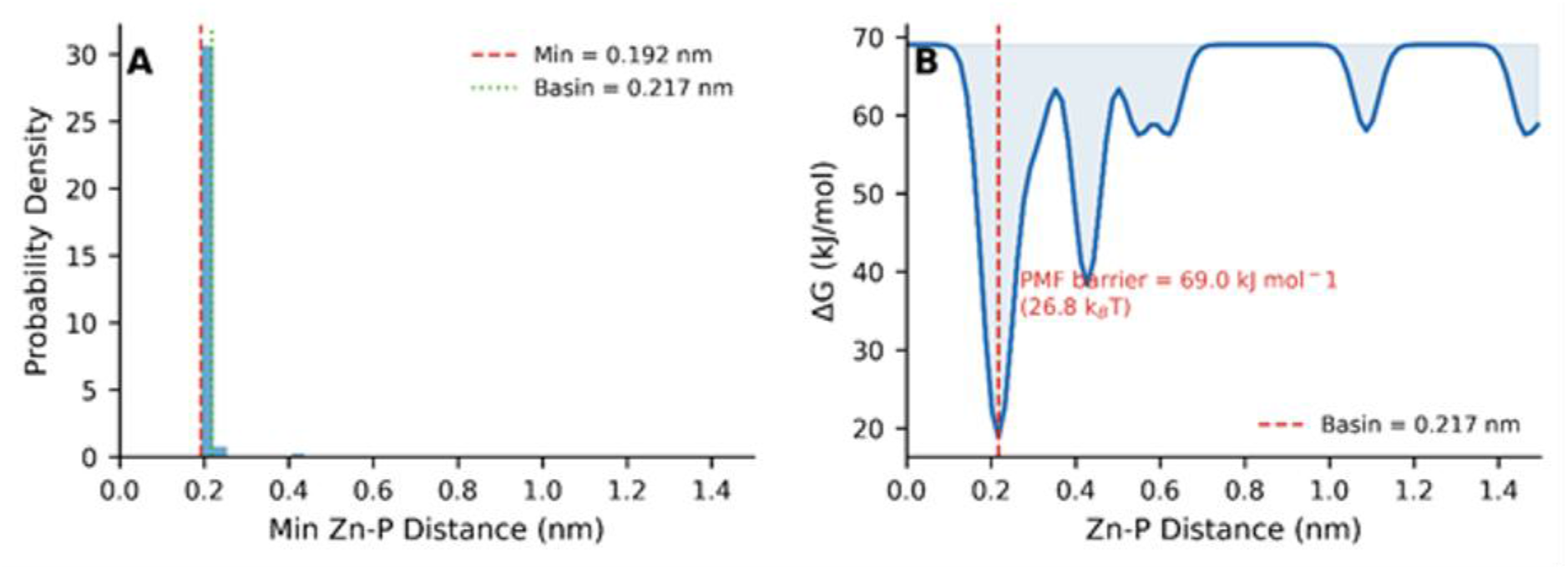
Probability distribution and potential of mean force (PMF) for ZnO nanocluster adsorption. (A) Probability density of the minimum Zn–phosphate (Zn–P) separation calculated from the equilibrated post-contact portion of the molecular dynamics trajectory (t ≥ 15 ns). The dominant adsorption basin is centered at 0.217 nm, while the minimum sampled separation is 0.192 nm. (B) PMF reconstructed from the probability distribution using G(r) = −k_BT ln P(r) at 310 K. The free-energy profile exhibits a deep adsorption basin centered at 0.217 nm with a barrier of approximately 69.0 kJ mol⁻¹ (≈26.8 k_BT), indicating a thermodynamically stable membrane-associated state.

**Figure S7.**
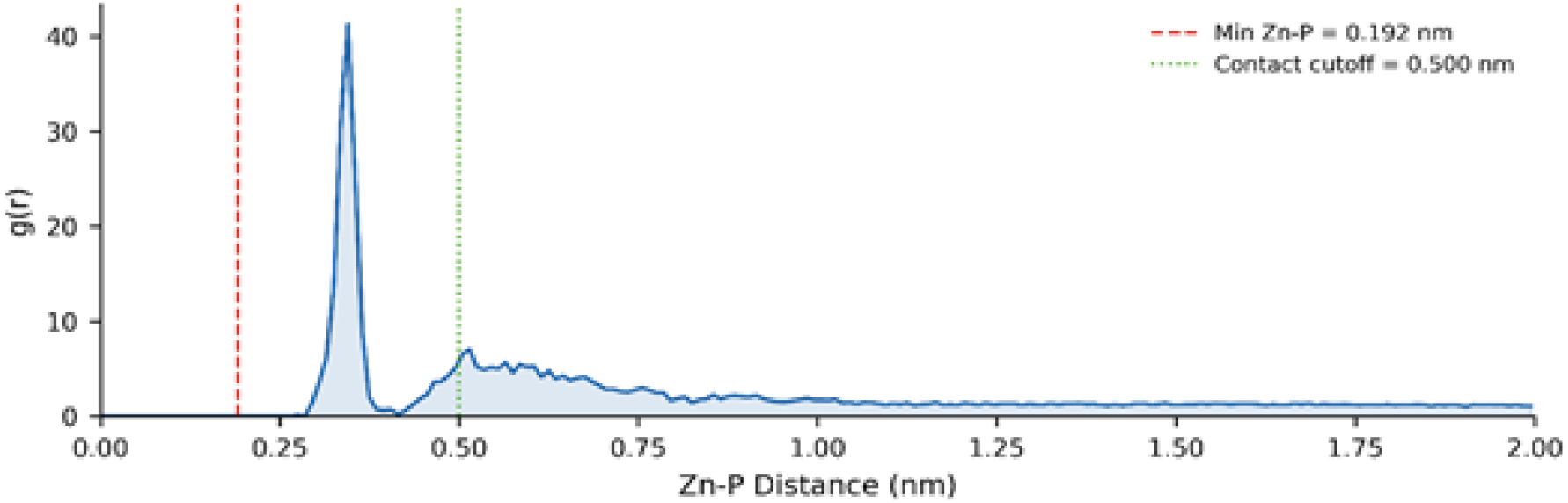
Radial distribution function (RDF), g(r)g(r)g(r), between surface Zn atoms of the ZnO nanocluster and phospholipid phosphate groups following membrane adsorption. The pronounced first coordination peak indicates a well-defined Zn–phosphate coordination shell. The red dashed line marks the minimum sampled Zn–P separation (0.192 nm), while the green dotted line denotes the 0.50 nm distance cutoff used to define Zn–phosphate coordination throughout the molecular dynamics analyses.

**Figure S8.**
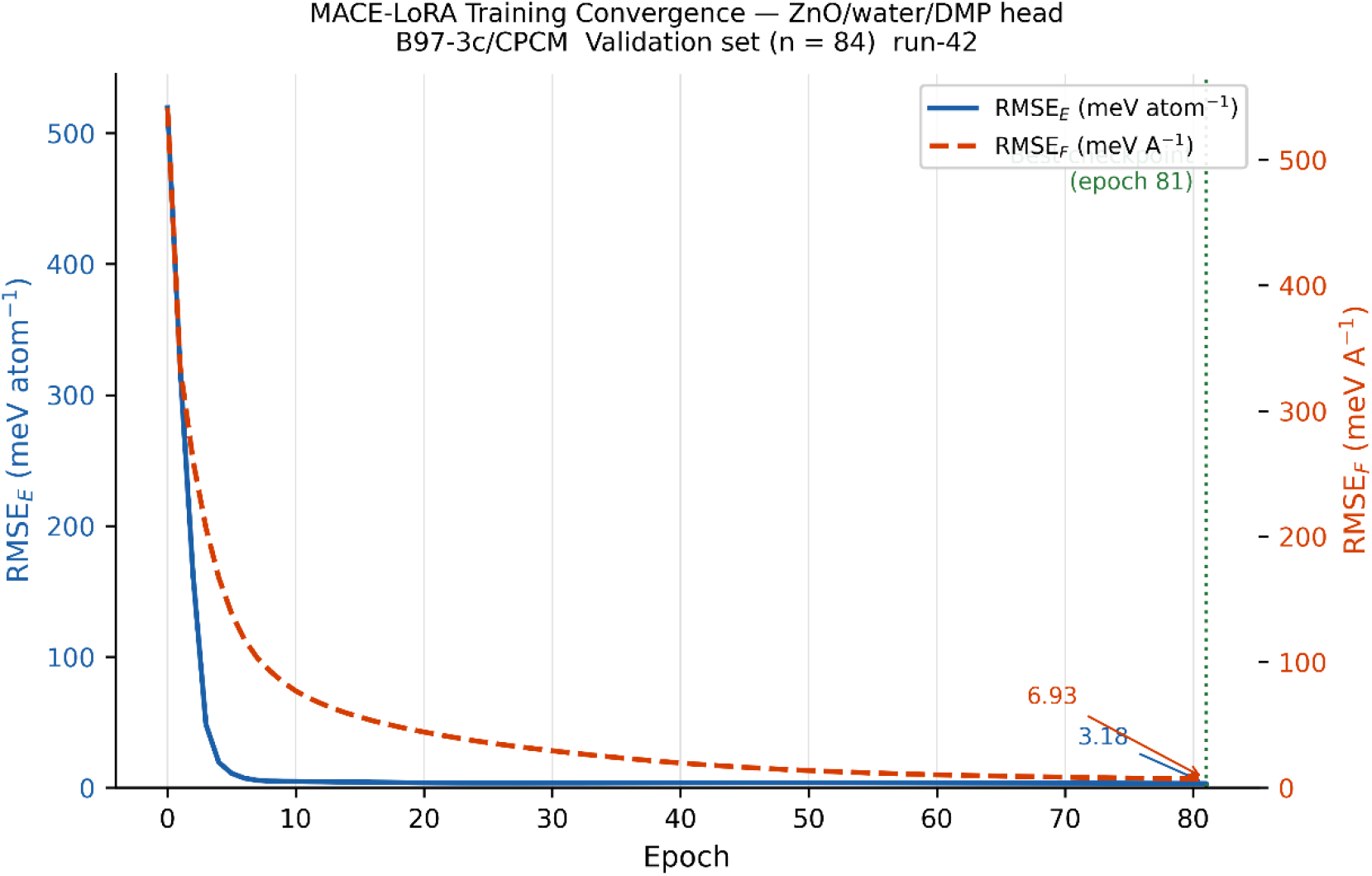
Convergence of MACE-LoRA training for the ZnO–water–DMP dataset. Evolution of the validation energy root-mean-square error (RMSEE_EE) and force root-mean-square error (RMSEF_FF) during training against B97-3c/CPCM reference data. The selected checkpoint (epoch 81) achieved final validation errors of RMSEE_EE = 3.18 meV atom⁻¹ and RMSEF_FF = 6.93 meV Å⁻¹, demonstrating stable convergence of the machine-learning interatomic potential subsequently used for interaction-energy calculations. The corresponding numerical validation statistics are summarized in Table S2.

**Figure S9.**
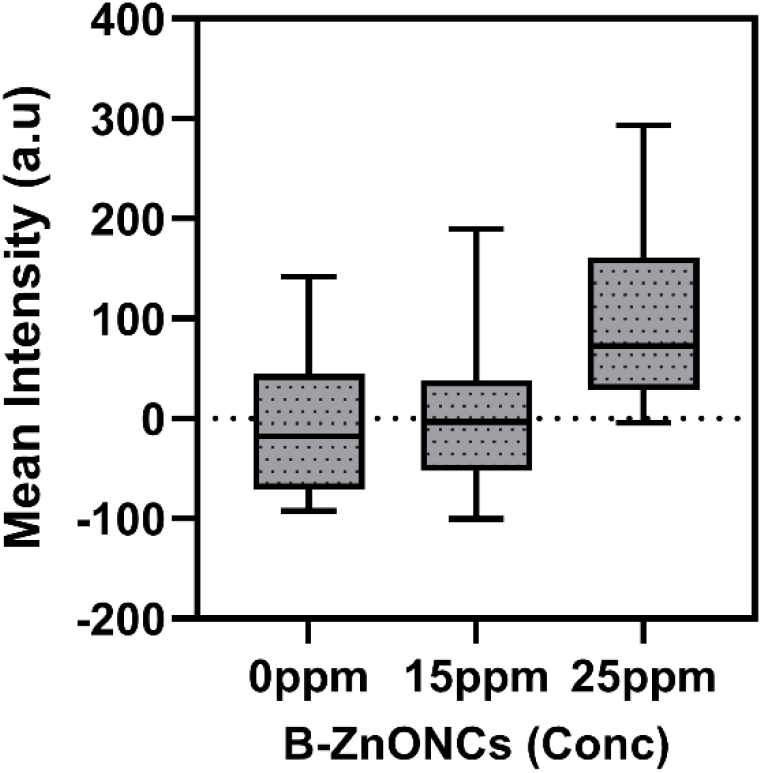
Reduction in Mean Fluorescence intensity of Mitosox green by the effect of B-ZnONCs in A549 cells. The normalised graph in Figure 8A shows higher mitosox green fluorescence in the treated group compared with control A549 cells, with a significant increase in the 25 ppm B-ZnONC-treated group.

**Fig S10.**
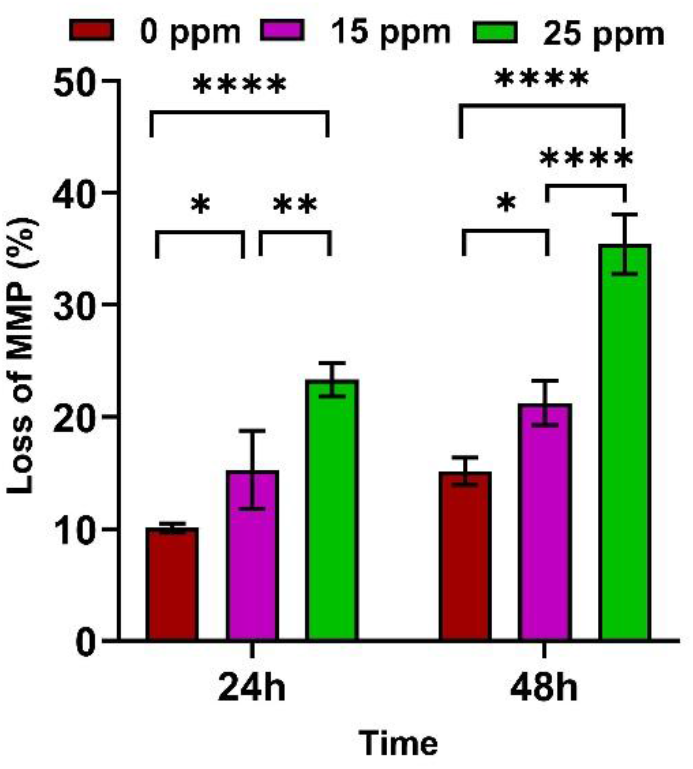
The effect of B-ZnONCs on loss of mitochondrial membrane potential (MMP) with reduced rhodamine 123 fluorescence. The significant increase in elevated mean fluorescence of depolarized MMP by reduced rhodamine 123 (Fig 8A), indicating mitochondrial depolarization or mitochondrial stress, compared to control A549 cells. A significant increase in reduced rhodamine 123 in A549 cells treated with B-ZnONCs (15 and 25 ppm) indicated MMP depolarization. Statistical significance is represented as p< 0.05 (*), p< 0.01 (**), p< 0.001 (***), and p< 0.0001 (****)

**Figure S11.**
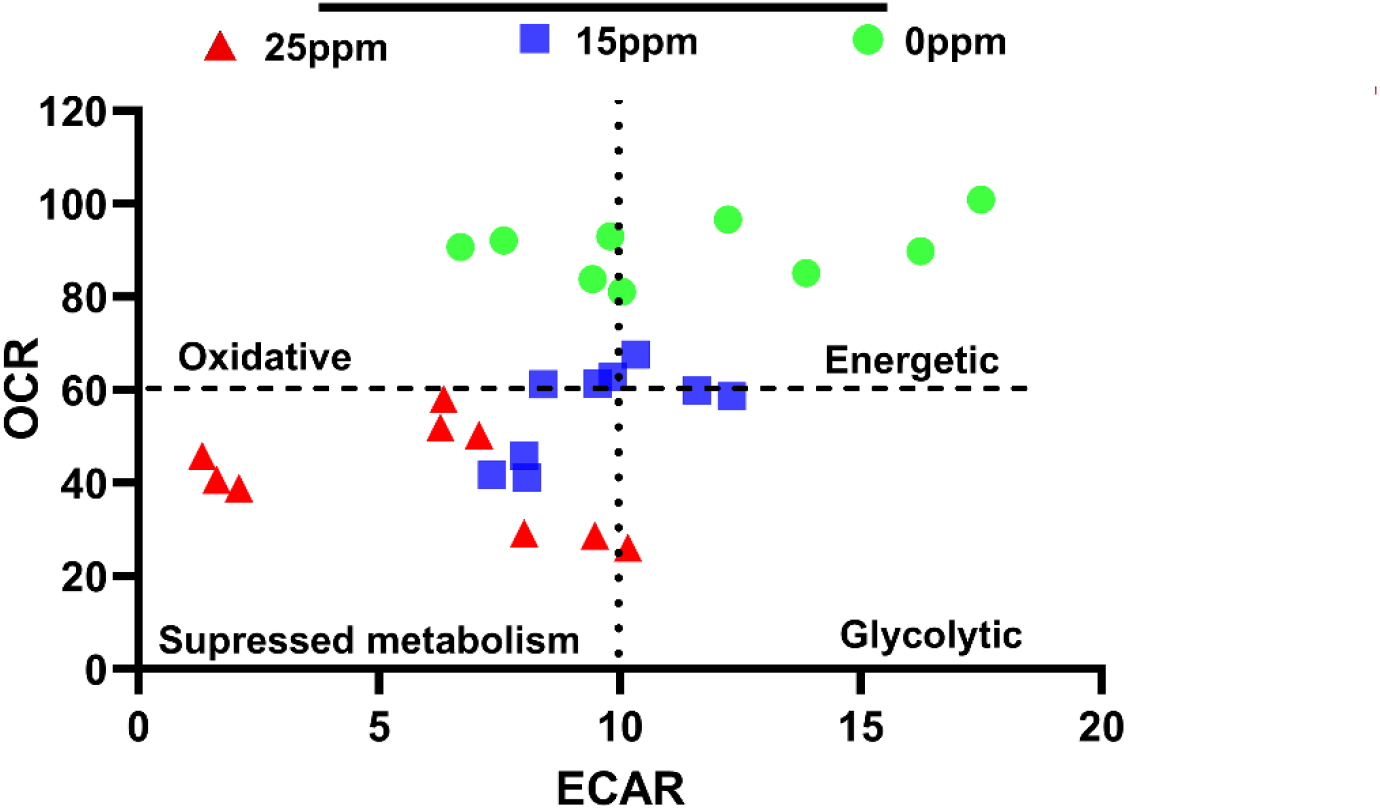
OCR–ECAR metabolic phenotype plot showing the different concentrations of B-ZnONCs affect cellular bioenergetics by Seahorse analysis. The X-axis shows ECAR, representing predominantly glycolytic activity. Y-axis showing OCR, representing predominantly mitochondrial oxidative phosphorylation (OXPHOS). The dashed lines at approximately ECAR=10 and OCR=60 divide the plot into four metabolic states: the upper-right energetic state, characterised by high oxidative and glycolytic activity, observed in control A549 cells. However, B-ZnONCs treatment induced a concentration-dependent shift from an energetically active phenotype toward metabolic suppression, characterized by progressive reductions in both mitochondrial respiration (OCR) and glycolytic activity (ECAR), with 25 ppm treatment producing the most pronounced bioenergetic impairment.

**Figure S12.**
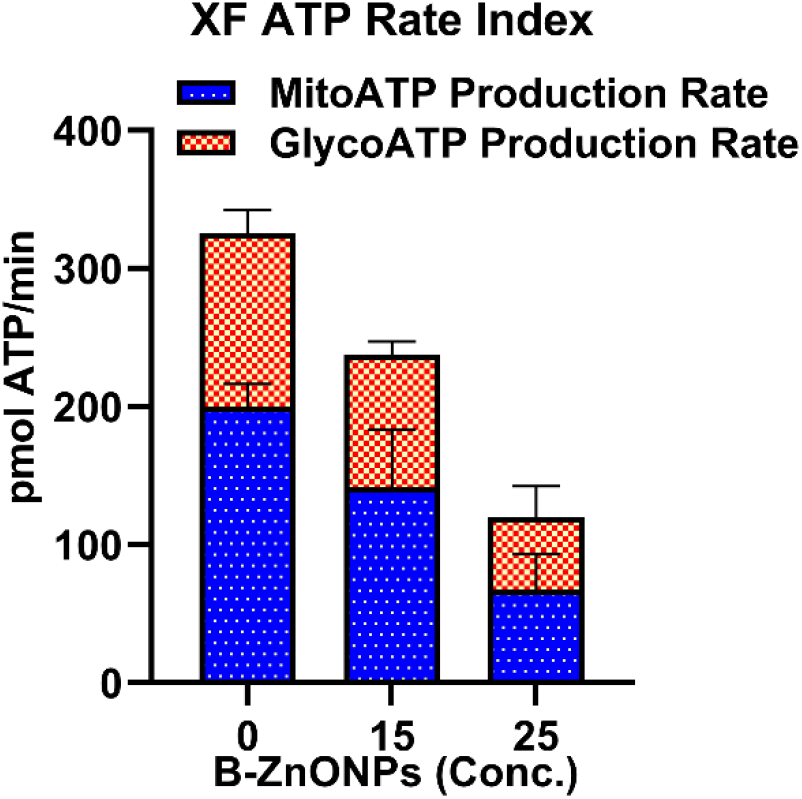
The XF ATP Rate Index, comparing mitochondrial ATP production (MitoATP) with glycolytic ATP production (GlycoATP) following treatment with B-ZnONCs by Seahorse analysis. A concentration-dependent reduction in cellular ATP production following B-ZnONCs exposure. Importantly, both major ATP-generating pathways are suppressed as mentioned in Fig 9D-F. The 25 ppm B-ZnONCs treatment produces the most severe phenotype, with a ∼2/3 reduction in total ATP production compared with control A549 cells.

**Figure S13.**
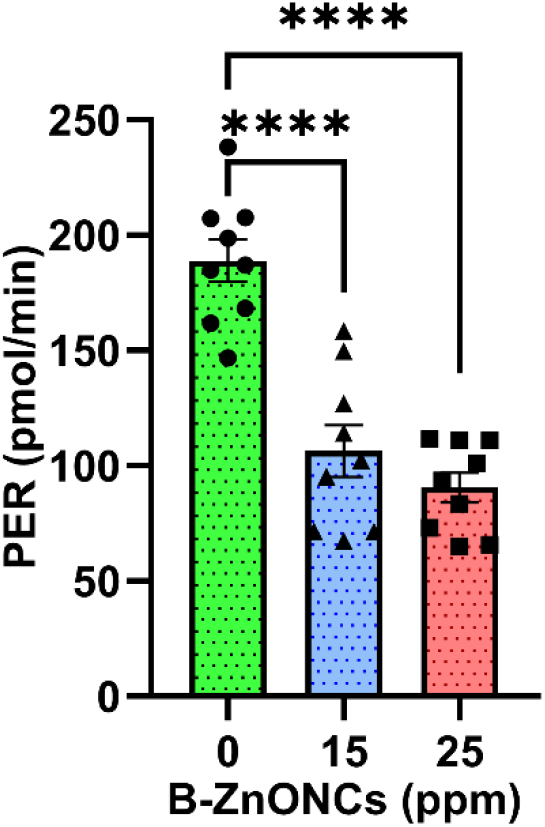
The effect of B-ZnONCs on the PER of cells, showing extracellular acidification and predominantly glycolytic proton production by Seahorse analysis. B-ZnONC exposure produced a concentration-dependent suppression of PER, suggesting reduced glycolytic flux and/or reduced proton extrusion. The significant reduction at 25 ppm is consistent with the OCR-ECAR profile (Fig. 9A-B), in which 25 ppm B-ZnONCs caused a pronounced suppression of both oxidative and glycolytic metabolism. Finally, B-ZnONCs induce a significant bioenergetic collapse, rather than merely switching cells from oxidative phosphorylation to glycolysis, compared with control A549 cells. Statistical significance is represented as p< 0.0001 (****).

### Supplementary Tables

**Table S1.**
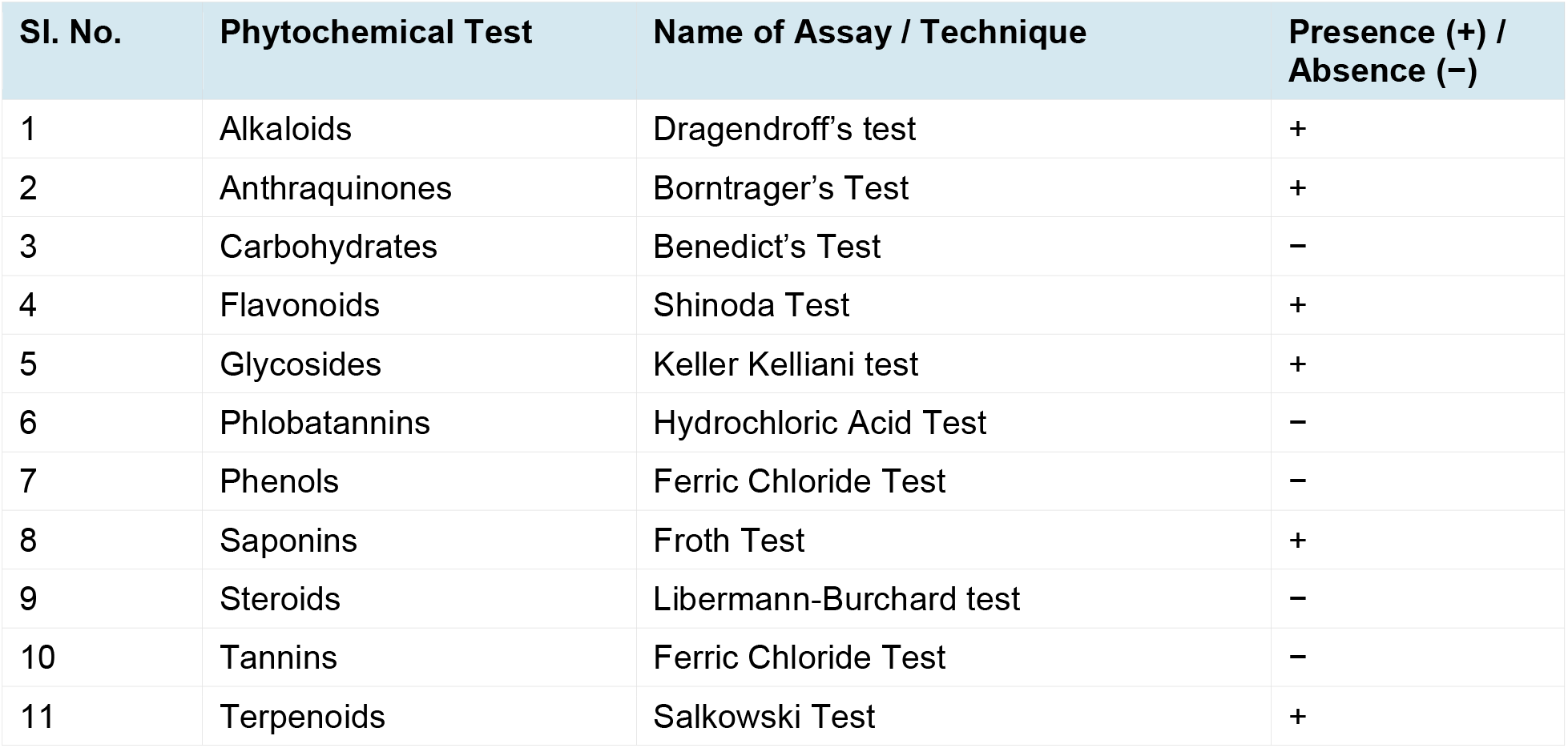
Qualitative phytochemical screening of the aqueous petal extract of Cascabela thevetia (L.) Lippold.

| **Sl. No.** | **Phytochemical Test** | **Name of Assay / Technique** | **Presence (+) / Absence (−)** |
|---|---|---|---|
| 1 | Alkaloids | Dragendroff’s test | + |
| 2 | Anthraquinones | Borntrager’s Test | + |
| 3 | Carbohydrates | Benedict’s Test | − |
| 4 | Flavonoids | Shinoda Test | + |
| 5 | Glycosides | Keller Kelliani test | + |
| 6 | Phlobatannins | Hydrochloric Acid Test | − |
| 7 | Phenols | Ferric Chloride Test | − |
| 8 | Saponins | Froth Test | + |
| 9 | Steroids | Libermann-Burchard test | − |
| 10 | Tannins | Ferric Chloride Test | − |
| 11 | Terpenoids | Salkowski Test | + |

**Table S2.** Validation statistics for the MACE-LoRA machine-learning interatomic potential. Force and energy accuracy of the LoRA-adapted MACE potential (Default/downstream head) against B97-3c/CPCM reference data, evaluated on the held-out validation set (n = 84 structures) at the selected checkpoint (epoch 81). Overall statistics are computed directly from the training/validation log; per-subsystem values are transcribed from the validation summary figure (Figure S4).

| Subsystem | N | MAE_E (meV/atom) | RMSE_E (meV/atom) | MAE_F (meV Å<sup>−1</sup>) | RMSE_F (meV Å<sup>−1</sup>) |
|---|---|---|---|---|---|
| Zn12O12(OH)4HCOO<sup>−</sup> (bare cluster) | 26 | 1.91 | 1.92 | 3.5 | 4.9 |
| fZnO + H2O | 29 | 1.94 | 1.97 | 4.0 | 7.7 |
| fZnO + DMP | 29 | 4.70 | 4.71 | 4.3 | 7.5 |
| Overall | 84 | 2.88 | 3.18 | 3.98 | 6.93 |

*Note: The Overall row in Table S2 is derived directly from the raw MACE-LoRA training/validation log (final epoch-81 evaluation pass for the Default head) and is not a weighted average of the per-subsystem rows above it. Per-subsystem rows have not yet been independently cross-verified against a raw per-subsystem log file and should be re-checked if such a file becomes available.*

**Table S3.** Local versus global membrane thickness and area-per-lipid statistics for the ZnO–membrane system. Mean ± SD values (block-averaged) for bilayer thickness and area per lipid (APL), compared between the global (whole-bilayer) average and the local region within 2.0 nm of the ZnO nanocluster contact footprint, across pre-contact, post-contact, and membrane-only control conditions. Statistical comparisons were performed using Welch’s two-sample t-test; effect sizes are reported as Cohen’s d. Significance: * p < 0.05, ** p < 0.01, ns = not significant.

| Metric | Comparison | Mean (ZnO) | Mean (Control) | % change | p-value | Cohen's d | Sig. |
|---|---|---|---|---|---|---|---|
| Global thickness (nm) | Post-contact vs. Control | 3.721 | 3.750 | −0.75% | 0.068 | 1.020 | ns |
| Global thickness (nm) | Pre-contact vs. Control | 3.763 | 3.750 | +0.35% | 0.613 | 0.439 | ns |
| Local thickness (nm) | Post-contact vs. Control | 3.685 | 3.757 | −1.94% | 0.165 | 0.826 | ns |
| Local thickness (nm) | Pre-contact vs. Control | 3.678 | 3.757 | −2.12% | 0.049 | 1.491 | * |
| Global APL (nm<sup>2</sup>) | Post-contact vs. Control | 0.8546 | 0.8506 | +0.47% | 0.206 | 0.674 | ns |
| Local APL (nm<sup>2</sup>) | Post-contact vs. Control | 1.2622 | 1.1010 | +14.65% | 0.0015 | 2.118 | ** |

### Supplementary Note (SN)

**SN-1:** The DFT-derived classical force-field parameters and associated molecular dynamics input/analysis files for the dual-functionalised Zn₁₂O₁₂(OH)₄HCOO⁻ nanocluster (Sinha, Sangram; Chatterjee, Eilita; DOI: 10.5281/zenodo.21985551) are deposited on Zenodo and currently restricted pending publication of the associated manuscript; access will be made available to reviewers upon request.

**SN-2:** The trained MACE-LoRA interatomic potential (zno_water_dmp_lora_v4) used for the membrane simulations reported here is similarly deposited on Zenodo (Sinha, Sangram; DOI: 10.5281/zenodo.21564141) and is currently restricted pending publication; a confidential access link is available to reviewers upon request. Both datasets will be made publicly available upon acceptance of their respective manuscripts.

## Notes

### Competing Interest Statement

The authors have declared no competing interest.

